# Neuronal subtype specification and functional maturation diverge during postnatal hypothalamic neurogenesis

**DOI:** 10.64898/2026.12.21.775913

**Authors:** Leighton H. Duncan, Juhyun Kim, Sooyeon Yoo, Solange P. Brown, Seth Blackshaw

## Abstract

Hypothalamic tanycytes generate neurons postnatally, but it is not clear whether these acquire the molecular and functional properties of embryonically-generated neurons. Here, we combine genetic lineage tracing, spatial transcriptomics and electrophysiology to characterize tanycyte-derived neurons (TDNs) in mice. Wild-type TDNs are predominantly GABAergic and acquire the molecular identities and regional distributions of established hypothalamic neuronal subtypes, yet preferentially remain near the ventricle, retain progenitor-associated gene expression and express lower levels of genes involved in synaptic function. In adulthood, these neurons exhibit more depolarized resting membrane potentials, lower input resistance, reduced excitability and diminished synaptic input relative to neighboring neurons. Deletion of *Nfia/b/x* in tanycytes increases neuronal production and subtype diversity and normalizes input resistance and spontaneous postsynaptic current amplitudes, but other molecular and electrophysiological differences persist. These findings reveal a dissociation between neuronal subtype specification and functional maturation during postnatal hypothalamic neurogenesis.

## Introduction

Neural circuits in the mediobasal hypothalamus regulate feeding and metabolism throughout life, yet this region also contains a population of radial glia-like cells, known as tanycytes, that line the third ventricle and extend processes into the hypothalamic parenchyma^1–7^. Although the vast majority of mediobasal hypothalamic neurons are generated between embryonic days 11 and 14^8–12^, tanycytes continue to generate small numbers of neurons postnatally^13–15^. Tanycytes share molecular features with embryonic radial glia, and their proliferation can be stimulated by growth factors and high-fat diet^13,14,16–19^. Targeted inhibition of tanycyte proliferation alters long-term body weight^13,14^, suggesting that postnatal hypothalamic neurogenesis may contribute to metabolic regulation. However, how these newly generated neurons contribute to established hypothalamic circuits remains unclear.

These findings raise the fundamental question of whether tanycyte-derived neurons (TDNs) acquire the molecular identities, anatomical positions, and physiological properties of embryonically-generated hypothalamic neurons, or if on the other hand they constitute a functionally distinct neuronal population. The rarity of TDNs and the difficulty of characterizing them within intact tissue have hindered efforts to address this question. We previously showed that the neurogenic potential of tanycytes is suppressed by the Nuclear Factor I (NFI) family transcription factors *Nfia*, *Nfib* and *Nfix* (*Nfia/b/x*)^14,15^. Whether removal of this barrier to neurogenic competence also alters the identity and functional maturation of TDNs remains unknown, however.

Here, we combine genetic lineage tracing, spatial transcriptomics and brain slice electrophysiology to characterize TDNs in control and *Nfia/b/x*-deficient mice. Wild-type TDNs acquire the molecular identities and regional distributions of established hypothalamic neuronal subtypes, but remain preferentially localized near the third ventricle, retain expression of neural progenitor-enriched genes, and exhibit incomplete functional maturation. Deletion of *Nfia/b/x* substantially increases the abundance and subtype diversity of TDNs and mitigates some electrophysiological deficits, but does not eliminate their molecular, anatomical or functional differences from embryonically-generated neurons. These findings reveal that neuronal production, subtype specification and functional maturation are subject to distinct constraints during postnatal hypothalamic neurogenesis, and raises the possibility that TDNs may play distinct roles in regulating core homeostatic neural circuitry.

## Results

### High-resolution spatio-temporal mapping resolves the neuronal and glial architecture of the postnatal mediobasal hypothalamus

Understanding postnatal hypothalamic neurogenesis in detail requires resolving the lineage, molecular identity, and spatial position of newly generated neurons within intact tissue. We therefore combined tanycyte lineage tracing, Xenium *in situ* transcriptomics, post-Xenium immunofluorescence, and whole-cell patch-clamp recording of lineage-traced neurons (**Fig. 1a**). We first constructed a whole-transcriptome reference atlas of 418,527 hypothalamic cells and nuclei by integrating single-cell and single-nucleus RNA-seq datasets from the whole hypothalamus spanning postnatal day 8 through P360, along with FACS-sorted GFP-positive tanycyte-derived cells (TDCs) from control and *Nfia/b/x*-deficient mice^15^ at P8, P17, and P45 (**Supplementary Fig. 1a,b**). Annotation against the Allen Brain Cell (ABC) Atlas^20–22^ using MapMyCells^20–22^ recovered 28 classes and 149 subclasses, 82% of ABC classes and 44% of ABC subclasses (**Supplementary Fig. 1c,d**). This reference dataset guided design of a custom 347-gene Xenium *in situ* transcriptomic panel (**Supplementary Fig. 1e; Supplementary Tables 1–4**). We tested this probeset across five postnatal timepoints from P16 through P347, resolving cell class identity and transcriptional signatures, and the molecular boundaries of hypothalamic nuclei within intact sections (**Fig. 1a–c**).

**Figure 1:**
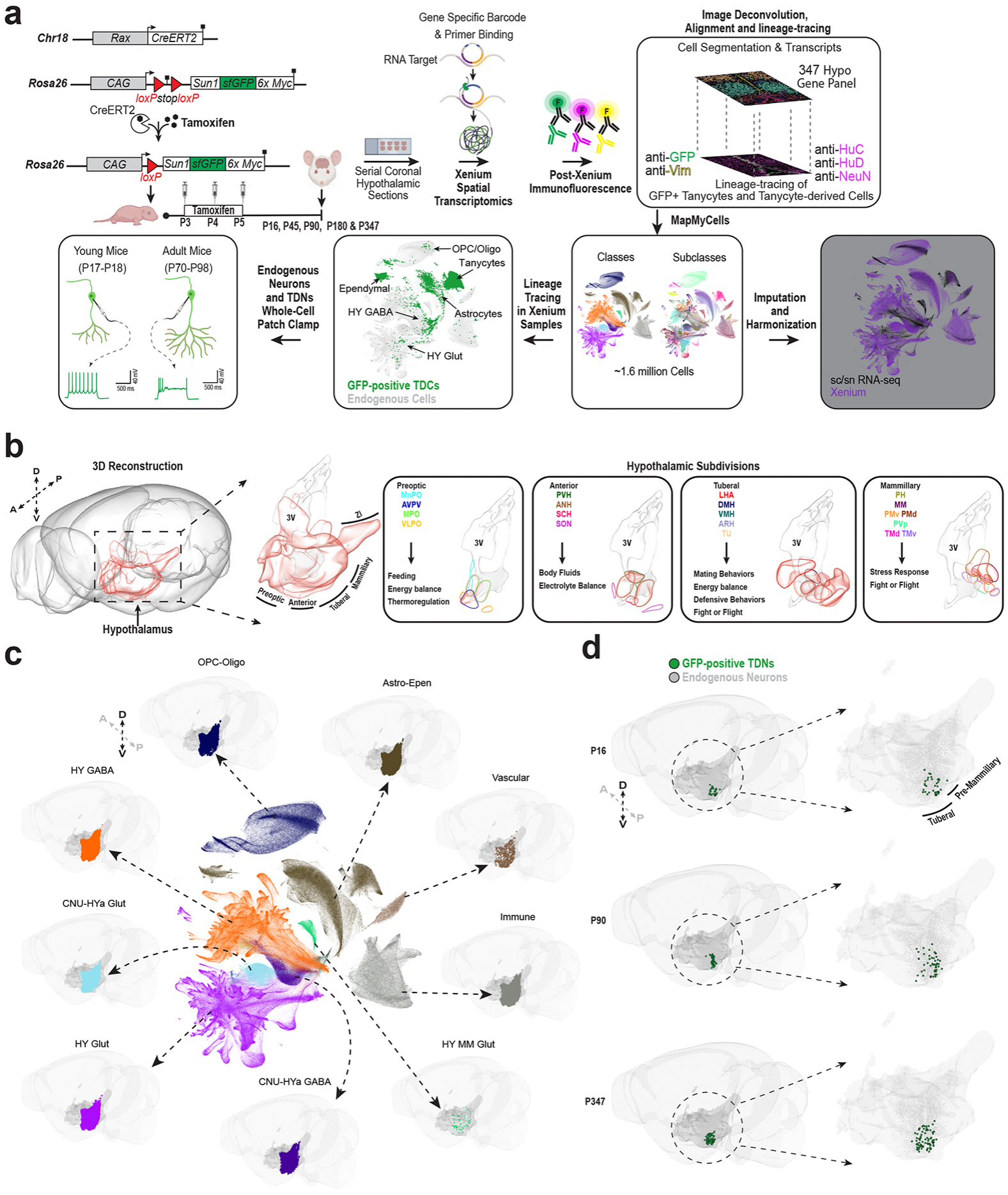
A spatiotemporal transcriptomic atlas of the postnatal hypothalamus to characterize tanycyte-derived neurons. **a**, experimental design. Tanycytes of *Rax*-CreER^T2^; *Rosa26*-CAG-lox-stop-lox-Sun1-sfGFP-6×Myc mice were labelled by tamoxifen at P3 to P5, and serial coronal hypothalamic sections were profiled at P16, P45, P90, P180 and P347 by Xenium *in situ* transcriptomics with a 347 gene panel, followed by immunostaining for GFP, vimentin, HuC/D and NeuN on the same sections. Cells were segmented, annotated with MapMyCells against the Allen Brain Cell atlas, and integrated with a reference sc/snRNA-seq atlas, which was also used to impute whole transcriptome expression. GFP^+^ tanycyte derived cells (TDCs) were identified by lineage tracing, and TDNs and neighboring endogenous neurons were recorded by whole cell patch clamp in young and adult mice. **b**, three-dimensional reconstruction of the hypothalamus in the Allen Common Coordinate Framework (CCF) and its preoptic, anterior, tuberal and mammillary subdivisions, with their nuclei and main functions. **c**, UMAP of 1,642,004 cells (354,714 control sc/snRNA-seq and 1,287,290 control Xenium cells) colored by class (center), with the Xenium cells of each class at P180 shown in the CCF brain. **d**, control GFP^+^ TDNs (green) and endogenous neurons (gray) in the CCF brain at P16, P90 and P347 (left) and in the hypothalamus, with tuberal and premammillary levels marked (right); 42, 55 and 91 TDNs. In **c** and **d**, only cells from sections that passed registration quality control and lie within the Allen hypothalamus are shown. 3V, third ventricle; A, anterior; P, posterior; D, dorsal; V, ventral.

Mapping GFP-positive TDCs onto this reference revealed that tanycytes give rise to a broad range of cell types, with TDCs spanning 18 classes and 48 subclasses and representing 64% of the classes present in the full reference atlas (**Supplementary Fig. 2a–d**), and TDC classes and subclasses were most similar to the corresponding types of the Allen Brain Cell atlas (**Supplementary Fig. 2e,f**). The relative composition of TDCs was genotype dependent. In control mice, the great majority of TDCs were glial, adopting tanycyte, ependymal, astrocyte, and oligodendrocyte identities, with TDNs representing only a relatively small fraction of the lineage-traced population (**Supplementary Fig. 2b,c**), whereas loss of *Nfia/b/x* shifted tanycyte fate toward neuronal lineages and expanded both TDN abundance and subclass diversity, including subtypes nearly undetectable in controls (**Supplementary Fig. 2c,d**). Classes absent from the TDC dataset were mostly non-hypothalamic, implying that tanycyte neurogenic potential, even when substantially amplified, remains constrained to regionally appropriate fates. Strikingly, immature neuronal classes including DG-IMN Glut and OB-IMN GABA, identities absent from the adult hypothalamic ABC Atlas reference, were detected predominantly in *Nfia/b/x*-deficient mice (**Supplementary Fig. 2c,d**), pointing to TDNs that are either recently born or limited in their ability to complete maturation. Panel genes were expressed across tanycytes and tanycyte-derived classes and subclasses of the reference atlas (**Supplementary Fig. 3a**, and **Supplementary Tables 5 and 6**).

Neuronal class and subclass composition was stable from P16 to P347, and cell subtypes identified using Xenium closely matched their RNA-seq counterparts (**Supplementary Fig. 4a–i,** and **Supplementary Tables 7 and 8**). To further validate the molecular identities and spatial assignments of these neuronal populations, we integrated the spatial localization of transcripts with pan-neuronal protein markers HuC/D and NeuN, confirming the neuronal identity of each spatially assigned population (**Supplementary Fig. 5a–e**). Non-neuronal cell types showed their expected markers and proportions across ages (**Supplementary Fig. 6a–g**; **Supplementary Tables 9 and 10**), and post-Xenium immunostaining confirmed that GFP-positive ventricular cells were *Rax*-*CreER*-positive tanycytes and ependymal cells (**Supplementary Fig. 7a–f**).

### Molecular characteristics of tanycyte-derived neurons and glia

GFP-positive cells corresponding to the *Rax*-positive lineage were sparsely distributed within the mediobasal hypothalamus, collectively comprising approximately 0.5 to 1.2% of the total cells profiled at each time point (**Fig. 2a**). Classification of the 8,043 GFP-positive cells (**Fig. 2b,c**) revealed that the vast majority belonged to glial populations, comprising 95.2% of GFP-positive cells, predominantly tanycyte and ependymal identities, with a negligible number of oligodendrocyte lineage cells (7 cells total) (**Fig. 2d,h**). Tanycyte-derived neurons comprised only 4.8% of all GFP-positive cells (389 cells; **Fig. 2d**). TDNs were classified as either GABAergic (HY GABA, CNU-HYa GABA) or glutamatergic (HY Glut, CNU-HYa Glut), with GABAergic TDNs consistently more numerous. Across all time points, 74.8% of TDNs were GABAergic (71.7% HY GABA and 3.1% CNU-HYa GABA) and 25.2% were glutamatergic (23.9% HY Glut and 1.3% CNU-HYa Glut) (**Fig. 2d**).

**Figure 2:**
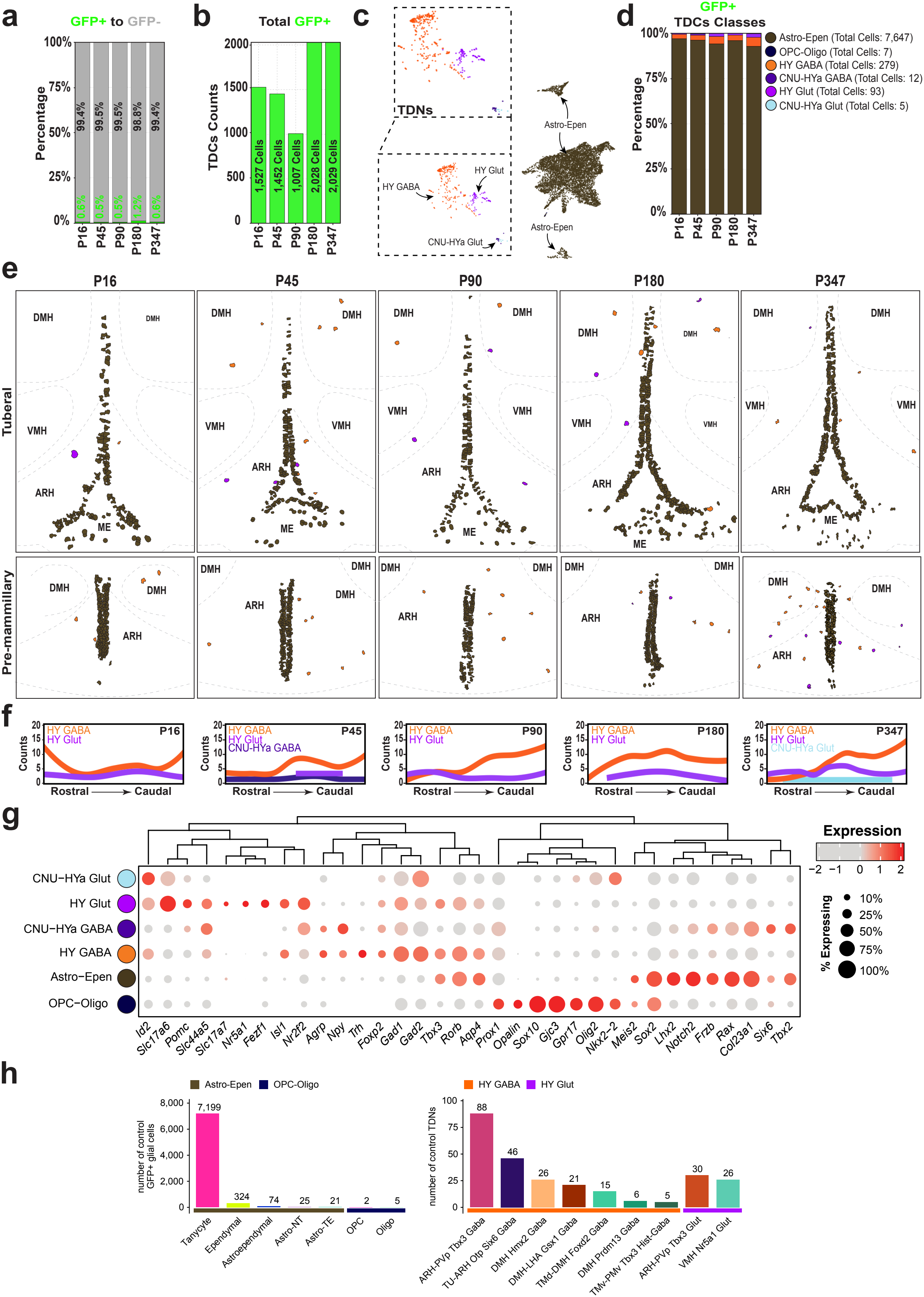
High resolution spatiotemporal mapping and transcriptomics of control tanycyte-derived neurons. **a**, GFP^+^ cells (green) as a percentage of all cells in the control Xenium atlas at P16, P45, P90, P180 and P347. **b**, number of GFP^+^ tanycyte derived cells (TDCs) captured at each age. **c**, UMAP of GFP^+^ TDCs colored by class; insets enlarge the tanycyte derived neurons (TDNs) of the HY GABA, HY Glut and CNU-HYa classes. **d**, class composition of GFP^+^ TDCs at each age; totals across ages are given in the key. **e**, spatial maps of GFP^+^ TDCs colored by class in tuberal (top) and premammillary (bottom) sections at each age; dashed lines outline hypothalamic nuclei. **f**, number of TDNs of each class along the rostral to caudal axis at each age, as smoothed curves across sections. **g**, dot plot of class marker genes in GFP^+^ TDCs, with hierarchical clustering of genes; color shows z scored mean expression and dot size the percentage of cells expressing. **h**, number of control GFP^+^ tanycytes and tanycyte derived glia in each glial subclass (left) and of TDNs in each neuronal subclass examined in Figs 3 and 4 (right), ages pooled; bars use subclass colors and the strips below mark classes. Sections are from one animal per age. ARH, arcuate nucleus; DMH, dorsomedial hypothalamus; VMH, ventromedial hypothalamus; ME, median eminence.

Representative spatial maps of the tuberal hypothalamus showed dense GFP-positive cells along the ventricular zone and sparse TDNs in the parenchyma (**Fig. 1d**, **Fig. 2e**). GABAergic TDNs were predominantly localized within the ARH/TU and DMH regions at all ages, whereas glutamatergic TDNs were enriched within the VMH, resembling the distributions of the corresponding endogenous populations, and TDNs were consistently dense in the premammillary hypothalamus (**Fig. 2e,f**). In control mice, GABAergic and glutamatergic TDNs were stable across the rostrocaudal axis at every age, centered about 1.6 to 1.7 mm caudal to bregma (mean 1.68 and 1.64 mm; paired Wilcoxon test across ages, *P* = 0.31), within the tuberal and premammillary hypothalamus (**Fig. 2f**).

Cross-method comparison confirmed that GFP-positive TDC subclasses corresponded to their endogenous counterparts: MetaNeighbor analysis showed that GFP-positive Xenium populations were most similar to the matching endogenous Xenium classes and to the corresponding FACS-sorted GFP-positive and endogenous populations profiled by scRNA-seq^15^ (**Supplementary Fig. 8a–c**). GFP-positive glial classes were most similar to the same endogenous glial class, whereas GFP-positive neuronal classes resembled endogenous neurons as a group rather than any single neuronal class. The two platforms also broadly agreed on cell type composition, with tanycytes dominating the GFP-positive population in both (90.1% by Xenium versus 88.0% by scRNA-seq; **Supplementary Fig. 8d,h**).

Subclustering of TDNs identified numerous known hypothalamic neuronal subclasses (**Fig. 2h**; **Supplementary Fig. 8g**). The GABAergic TDNs were transcriptionally diverse, the two most prominent subclasses being ARH-PVp Tbx3 GABA (31.5% of HY GABA TDNs) and TU-ARH Otp Six6 GABA (16.5%), whereas the glutamatergic TDNs were dominated by ARH-PVp Tbx3 Glut (32.3% of glutamatergic TDNs, 30 cells) and VMH Nr5a1 Glut (28.0%). A small fraction (10.8%, 42 cells) were misplaced or poorly annotated or segmented (Other/Misplaced TDNs).

TDNs consistently expressed canonical neuronal markers such as *Gad1*, *Gad2*, and *Slc17a6* (**Fig. 2g, Supplementary Tables 11 and 12**), and the 339 TDNs with a confident subclass assignment mapped to 14 reference subclasses (9 GABAergic and 5 glutamatergic), all of which correlated closely in their expression of diagnostic molecular markers with cell subtypes previously defined by the Allen Brain Atlas^20–22^. Most mapped to arcuate/tuberal and dorsomedial subtypes, with smaller numbers of ventromedial and ventral tuberomammillary/premammillary subtypes (**Supplementary Fig. 8g**). Apart from rare anterior cells mapping to suprachiasmatic, bed nucleus of the stria terminalis or medial preoptic subtypes, TDNs corresponded to subtypes of mediobasal regions that contact tanycytes, in appropriate anterior-posterior and dorso-ventral locations.

TDN subclasses were also regionally biased along the rostro-caudal axis in a manner consistent with their assigned nuclei, with arcuate/tuberal and dorsomedial subclasses recovered more frequently in mid and posterior sections of the sampled tuberal and anterior premammillary hypothalamus (**Supplementary Fig. 8i**).

Taken together, these data demonstrate that tanycytes give rise predominantly to glia, overwhelmingly tanycytes and ependymal cells, with a sparse parenchymal contribution of astrocytes and oligodendrocyte lineage cells, and to a smaller, transcriptionally diverse set of neurons that resemble endogenous mediobasal hypothalamic neurons in their neurotransmitter identity and anatomical position.

### Tanycyte-derived neurons acquire hypothalamic subtype identities while retaining a progenitor-like transcriptional signature

To define the molecular features of TDNs relative to other subtype-matched endogenous hypothalamic neurons, we profiled neurotransmitter, neuropeptide, neuromodulatory, and synaptic genes across all GFP-positive TDN subclasses identified in the Xenium dataset. For immunohistochemical validation, we focused on the tuberal and premammillary subclasses whose TDNs were present in sections immunostained after Xenium imaging (ARH, TU, VMH, DMH and TMd/TMv subclasses; **Figs. 3 and 4**); all TDN subclasses are shown in **Supplementary Fig. 9a,b** and **Supplementary Fig. 10a**. The three most abundant subclasses expressed the expected genes encoding fast acting-transmitter such as *Gad1* and *Gad2* in ARH-PVp Tbx3 and TU-ARH Otp Six6 GABAergic TDNs, and *Slc17a6* in ARH-PVp Tbx3 glutamatergic TDNs, which matched their lineage assignments (**Fig. 3b,d,e**; **Supplementary Tables 13 and 14**).

**Figure 3:**
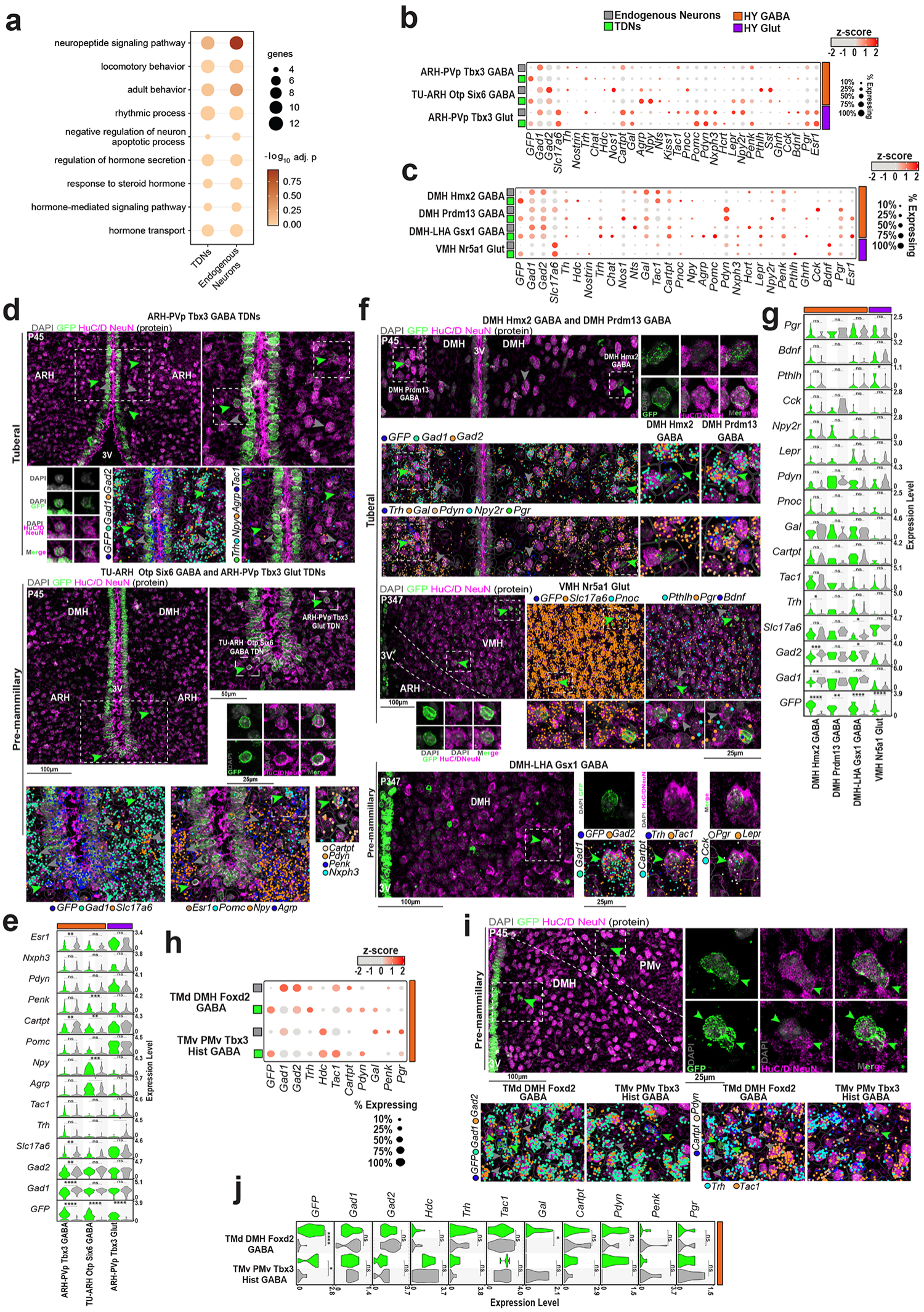
Control tanycyte-derived neurons acquire the molecular identities of endogenous hypothalamic GABAergic and glutamatergic neuron subclasses. **a**, Gene Ontology biological process terms of the genes shared by TDN and endogenous neuron markers (each versus GFP^+^ glia; log2 fold change > 0.25, adjusted *P* < 0.05), tested with enrichGO against the Xenium panel genes (terms with 10 to 500 panel genes); color, −log10 Benjamini–Hochberg adjusted *P*; size, number of genes. No term reaches adjusted *P* < 0.05 against the panel background. **b**, **c**, subclass marker genes in TDNs (green) and endogenous neurons (gray) of ARH and tuberal (**b**) and DMH and VMH (**c**) subclasses; color, z scored mean expression; size, percentage of cells expressing; orange and purple bars, HY GABA and HY Glut subclasses. **d**, TDNs of the ARH-PVp Tbx3 GABA, TU-ARH Otp Six6 GABA and ARH-PVp Tbx3 Glut subclasses in the tuberal and premammillary hypothalamus at P45. Top, immunostaining for DAPI (gray), GFP (green) and HuC/D and NeuN (magenta), with magnified boxed regions and single channel insets; bottom, Xenium transcripts of the same regions. Green and gray arrowheads mark GFP^+^ TDNs and neighboring GFP^−^ endogenous neurons. **e**, marker expression in TDNs (green) and endogenous neurons (gray) of the subclasses in **d**; violins show log normalized expression in cells pooled across ages, with the maximum at the end of each axis. **f**, as in **d** for DMH Hmx2 GABA and DMH Prdm13 GABA TDNs (P45, tuberal), VMH Nr5a1 Glut TDNs (P347) and DMH-LHA Gsx1 GABA TDNs (P347, premammillary). **g**, as in **e** for the subclasses in **f**. **h**, as in **b** for TMd-DMH Foxd2 GABA and TMv-PMv Tbx3 Hist GABA neurons. **i**, as in **d** for TMd-DMH Foxd2 GABA and TMv-PMv Tbx3 Hist GABA TDNs in the premammillary hypothalamus at P45; dashed lines mark nuclear boundaries. **j**, as in **e** for the subclasses in **h**. In **e**, **g** and **j**, two sided Wilcoxon rank sum test; ns, not significant; \**P* < 0.05; \*\**P* < 0.01; \*\*\**P* < 0.001; \*\*\*\**P* < 0.0001. Scale bars, 100 µm (overviews in **d**, **f** and **i**), 50 µm (**d**) and 25 µm (insets). 3V, third ventricle.

**Figure 4:**
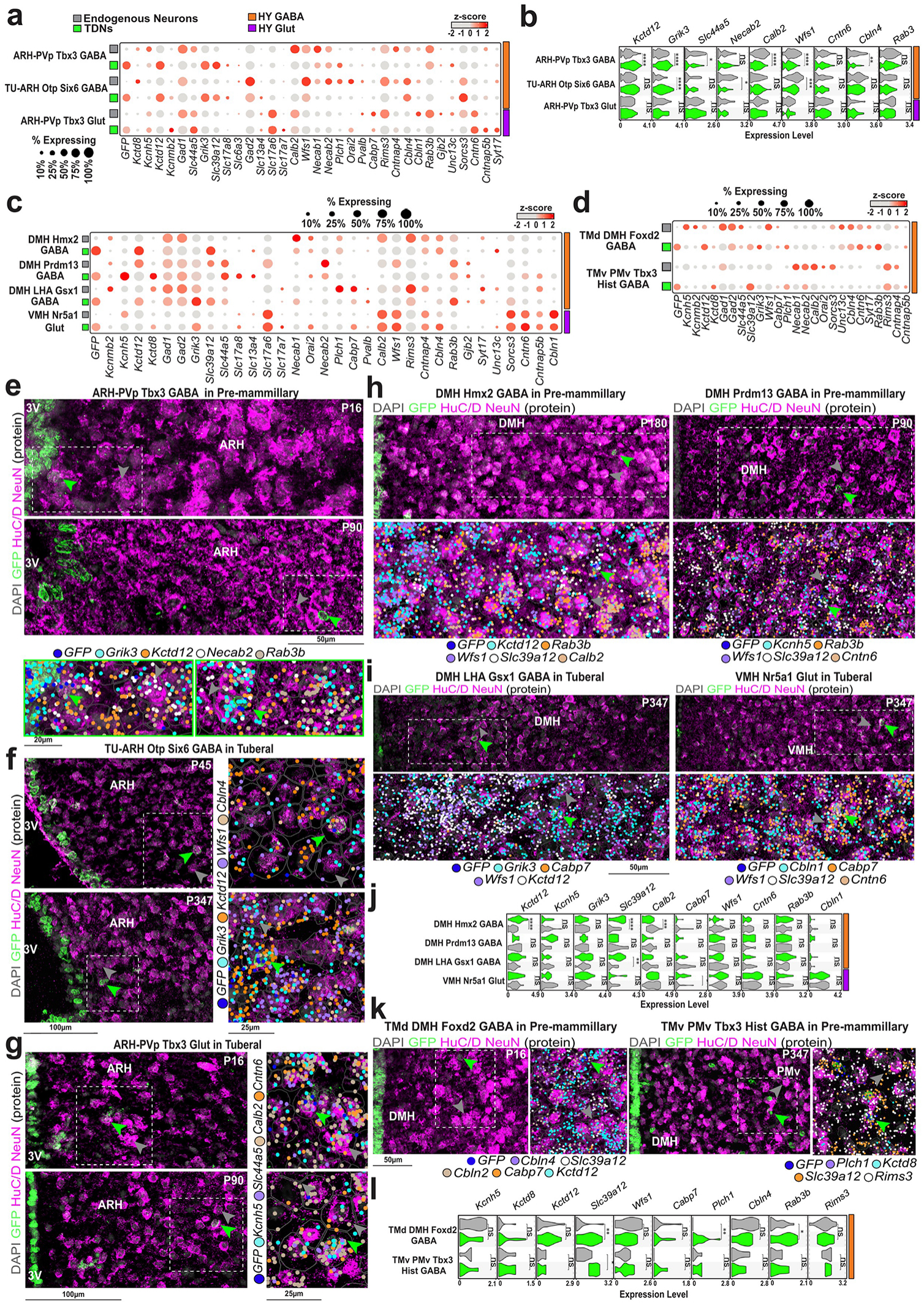
Spatial transcriptomic analysis of neurotransmitter transporters, ion channels and synaptic genes in TDNs and endogenous neurons. **a**, neurotransmitter transporter, ion channel, calcium binding and synaptic genes in TDNs (green) and endogenous neurons (gray) of the ARH-PVp Tbx3 GABA, TU-ARH Otp Six6 GABA and ARH-PVp Tbx3 Glut subclasses; color, z scored mean expression; size, percentage of cells expressing; orange and purple bars, HY GABA and HY Glut subclasses. **b**, expression of selected genes from **a** in TDNs (green) and endogenous neurons (gray); violins show log normalized expression in cells pooled across ages, with the maximum at the end of each axis. **c**, **d**, as in **a** for DMH Hmx2 GABA, DMH Prdm13 GABA, DMH-LHA Gsx1 GABA and VMH Nr5a1 Glut (**c**) and TMd-DMH Foxd2 GABA and TMv-PMv Tbx3 Hist GABA (**d**) neurons. **e**–**g**, TDNs of the ARH-PVp Tbx3 GABA subclass in the premammillary hypothalamus at P16 and P90 (**e**), TU-ARH Otp Six6 GABA subclass in the tuberal hypothalamus at P45 and P347 (**f**) and ARH-PVp Tbx3 Glut subclass in the tuberal hypothalamus at P16 and P90 (**g**). Immunostaining for DAPI (gray), GFP (green) and HuC/D and NeuN (magenta), with Xenium transcripts of the boxed regions for the genes indicated; cell outlines show segmentation. Green and gray arrowheads mark GFP^+^ TDNs and neighboring GFP^−^ endogenous neurons. **h**, **i**, as in **e** for DMH Hmx2 GABA (premammillary, P180) and DMH Prdm13 GABA (P90) TDNs (**h**) and DMH-LHA Gsx1 GABA and VMH Nr5a1 Glut TDNs in the tuberal hypothalamus at P347 (**i**). **j**, as in **b** for the subclasses in **c**. **k**, as in **e** for TMd-DMH Foxd2 GABA (P16) and TMv-PMv Tbx3 Hist GABA (P347) TDNs in the premammillary hypothalamus. **l**, as in **b** for the subclasses in **d**. In **b**, **j** and **l**, two sided Wilcoxon rank sum test; ns, not significant; \**P* < 0.05; \*\**P* < 0.01; \*\*\**P* < 0.001; \*\*\*\**P* < 0.0001. Scale bars, 100 µm (**f**, **g**), 50 µm (**e**, **h**, **i**, **k**), 25 µm (**f**, **g** insets) and 20 µm (**e** insets). 3V, third ventricle.

TDNs also acquired subclass-appropriate neuropeptide and hormone receptor expression such as *Tac1, Npy*, and *Agrp* in ARH-PVp Tbx3 GABAergic TDNs, *Pomc, Cartpt,* and *Penk* in TU-ARH Otp Six6 GABAergic TDNs, and *Esr1* in ARH-PVp Tbx3 glutamatergic TDNs (**Fig. 3b,d,e**). Comparable patterns were seen in the DMH Hmx2, DMH Prdm13, DMH-LHA Gsx1, and VMH Nr5a1 subclasses (**Fig. 3c,f,g**) and in the premammillary TMd DMH Foxd2 and TMv PMv Tbx3 Hist subclasses (**Fig. 3h–j**). TDNs expressed the neuropeptides that define their subclass, at a rate equal to or higher than endogenous neurons in 41 of 85 subclass and neuropeptide pairs and lower in the rest. In several comparisons the proportion of expressing cells was substantially higher in TDNs, for example *Penk* in TU-ARH Otp Six6 GABAergic neurons (52.2% of TDNs versus 13.0% of endogenous neurons) and *Trh* in DMH Hmx2 GABAergic neurons (30.8% versus 7.7%). Across all subclasses, TDNs were immunoreactive for HuC/D and NeuN (**Fig. 3d,f,i**), confirming that lineage-traced neurons meet multiple independent criteria for neuronal identity.

In contrast to genes for neurotransmitter biosynthetic enzymes and neuropeptides, expression of ion channel, calcium-binding, and synaptic structural genes diverged substantially between the two populations in a gene-selective manner (**Fig. 4a–l**). The most consistent spatial differences were genes that were detected in a higher proportion of TDNs relative to subclass-matched neurons. For instance, the ion channel-associated factor *Kctd12* was detected in a higher proportion of TDNs across all three regions sampled (for example 73.3% versus 40.0% of TMd-DMH Foxd2 GABA neurons), as was the kainate-type glutamate receptor *Grik3* (86.6% versus 56.1%) in the arcuate subclasses (**Fig. 4a–e,h,j–l**). The zinc transporter *Slc39a12* showed the largest divergence of any gene detected (73.3% versus 13.3%) in TMd-DMH Foxd2 GABA neurons (**Fig. 4d,k,l**). A smaller number of calcium-binding and synaptic organization-related genes, including *Wfs1* and *Cbln1*, were modestly higher in endogenous neurons, with most other genes in these categories closely matched between the two populations (**Fig. 4a–d,j,l**). Since only small numbers of TDNs generated premammillary-like neurons, data for these subtypes should be regarded as provisional.

To assess whether these gene expression differences reflect coherent transcriptional programs, we performed gene ontology enrichment on genes differentially expressed between TDNs and endogenous neurons. Relative to the GFP-positive non-neuronal (tanycyte-derived glial) cells, TDNs and endogenous neurons acquired closely comparable numbers of neuron-specific markers (121 and 127 genes, respectively; **Supplementary Fig. 11a**). These genes included neuropeptide signaling, hormone secretion and transport, and locomotory and rhythmic behavior pathways, although no term was significantly enriched relative to the targeted panel, which was itself designed around hypothalamic neuronal markers (**Fig. 3a**; **Supplementary Fig. 11d,e**). Direct comparison between the two populations identified a small divergent set of 47 genes higher in TDNs and 19 higher in endogenous neurons (**Supplementary Fig. 11b,c**). The TDN-enriched genes were dominated by progenitor and neurodevelopmental transcription factors (*Sox2*, *Sox9*, *Rax*, *Hes1*, *Nfia*, *Nfib*, *Nfix*, *Notch1*, *Notch2*, *Gli3*, *Rest*, *Lhx2*) and were enriched for cell fate commitment, neural precursor proliferation, and negative regulation of neuron differentiation, whereas genes higher in subtype-matched non-TDNs were enriched for calcium ion homeostasis, GABAergic synapse assembly, and presynaptic active zone organization (**Supplementary Fig. 12a,b**). Because these analyses were restricted to our targeted gene panel, they identify directional differences rather than genome-wide expression changes.

### *Nfia/b/x*-deficient tanycytes generate more diverse hypothalamic neuron subtypes and limited numbers of non-hypothalamic cell types

We previously observed that *Nfia/b/x*-deficient mice (TKO) generate large numbers of TDNs^15^. This raised the question of whether TDNs in the TKO mice consist of similar neuronal subtypes as wildtype TDNs. Hierarchical mapping was used to assign cell class and subclass identities (**Fig. 5a,b**). TDNs made up 0.92 to 0.97% of all cells per section, 15 to 37 fold more than in controls (**Fig. 5c**), and marker expression profiles were strongly correlated with subtype-matched GFP-negative cells (**Supplementary Fig. 13a–c,** and **Supplementary Tables 15 and 16**).

**Figure 5.**
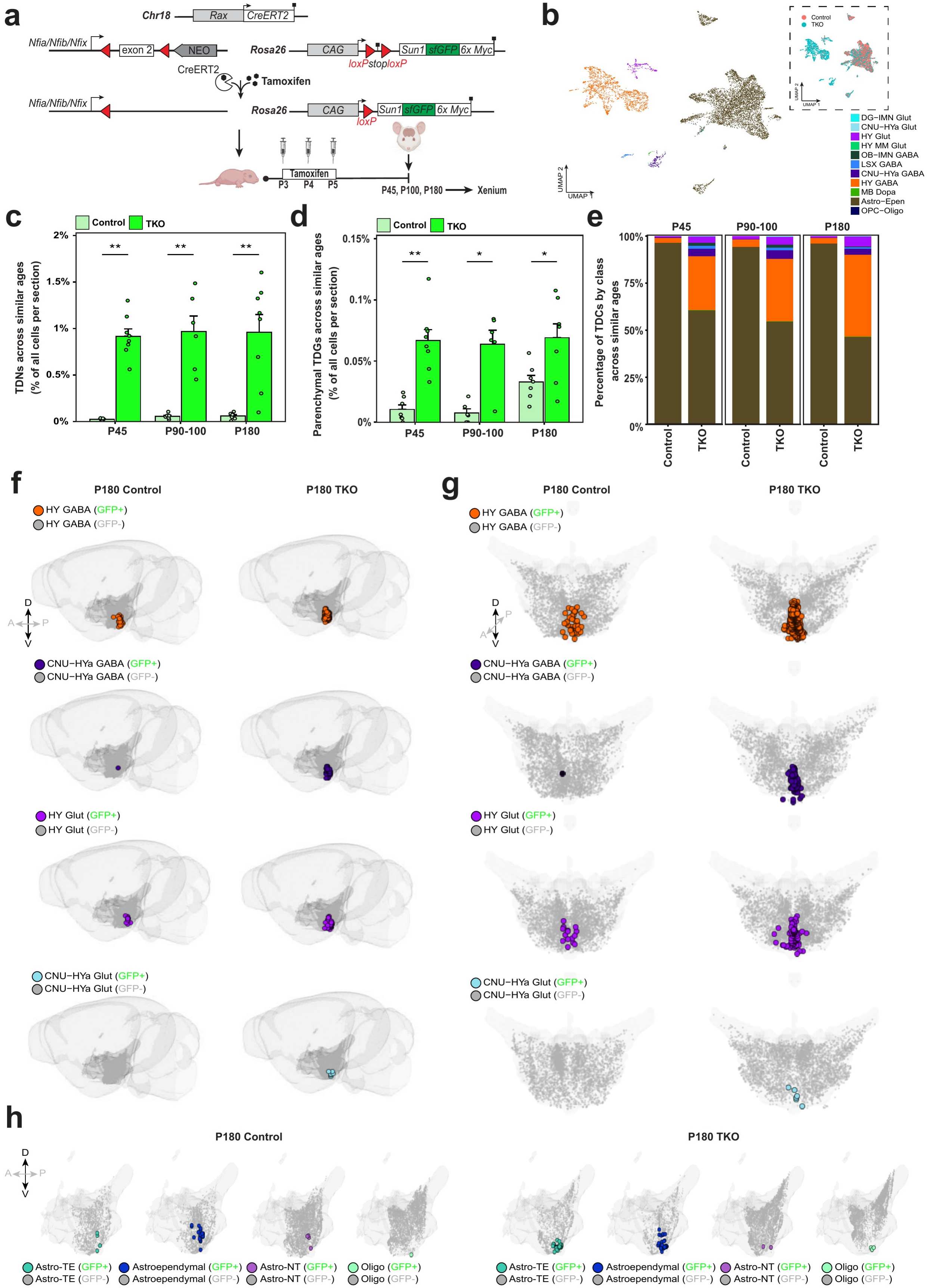
| TKO tanycytes generate many more neurons of diverse hypothalamic classes. **a**, lineage tracing strategy. *RaxCreER^T2^*; *Rosa26*:CAG lsl-*Sun1*-sfGFP mice with (TKO) or without (control) loxed *Nfia*, *Nfib* and *Nfix* alleles received tamoxifen at P3 to P5, and brains were analyzed by Xenium at P45, P90 to P100 and P180. **b**, UMAP of GFP^+^ cells from control and TKO mice colored by class; inset, colored by genotype. **c**, tanycyte derived neurons (TDNs) as a percentage of all cells per section. **d**, parenchymal tanycyte derived glia (TDGs; GFP^+^ astrocytes, OPCs and oligodendrocytes, excluding tanycytes and ependymal cells) as a percentage of all cells per section. **e**, class composition of GFP^+^ tanycyte derived cells at each age. **f**, **g**, P180 control and TKO brains registered to the Allen Common Coordinate Framework, showing GFP^+^ (colored) and GFP− (gray) cells of each neuronal class in sagittal views of the whole brain (**f**) and in the hypothalamus (**g**). **h**, as in **f**, for glial subclasses in the hypothalamus. In **c** and **d**, points are sections and bars show mean ± s.e.m.; sections are technical replicates from one animal per genotype per age, and only sections with at least 3 GFP^+^ tanycytes were analyzed (control, 7, 6 and 7 sections; TKO, 8, 6 and 8 sections at P45, P90 to P100 and P180). At each matched age, genotypes were compared by two sided Wilcoxon rank sum test with Benjamini–Hochberg correction across ages; TDNs were 37, 17 and 15 fold more abundant in TKO (adjusted *P* = 0.003, 0.005 and 0.003) and TDGs 6.4, 8.4 and 2.1 fold (adjusted *P* = 0.004, 0.019 and 0.043). Across ages, a binomial generalized linear mixed model (genotype and age fixed, animal and section random; likelihood ratio test) gave odds ratios of 21.4 for TDNs (*P* < 0.0001) and 4.5 for TDGs (*P* = 0.0004). \**P* < 0.05, \*\**P* < 0.01. D, dorsal; V, ventral; A, anterior; P, posterior.

Consistent with prior results^15^, the TKO mice generated primarily GABAergic neurons (28.5–43.4% of GFP-positive cells being HY GABA, 3.2–4.6% CNU-HYa GABA, 0.7–1.6% LSX GABA), along with a smaller fraction of glutamatergic neurons (3.4–5.3% HY Glut) (**Fig. 5e**). Parenchymal tanycyte derived glia were likewise more abundant than in controls at every age (2.1 to 8.4 fold, adjusted *P* = 0.004 to 0.043; **Fig. 5d**), and GFP-positive glial subclasses were distributed throughout the hypothalamus in both genotypes (**Fig. 5h**).

The subtype composition of TDNs in *Nfia/b/x*-deficient mice was largely stable over time: 21 of 25 subclasses with at least 20 TDNs did not change in abundance between P45 and P180 (binomial mixed model with section as a random effect, Benjamini–Hochberg adjusted *P* > 0.05; sections from one animal per age; **Supplementary Fig. 13d**). Of the remainder, SBPV-PVa Six6 Satb2 and PVR Six3 Sox3 GABAergic TDNs declined with age, and PVHd-SBPV Six3 Prox1 GABAergic TDNs varied without a consistent trend. Notably, mutant TDNs included certain neuronal subtypes not found in controls. These included the midbrain dopaminergic SNc-VTA-RAmb Foxa1 neurons, present at all ages (0.4 to 0.5% of TDNs), as well as the LSX GABA lateral septal neurons (**Supplementary Fig. 13b,d**). Immature OB-IMN GABA-like neuronal precursors were likewise not represented in control TDNs at P45 or older, but represented 3.7% of mutant TDNs at P45, 3.0% at P100 and 0.7% at P180, a decline with age (adjusted *P* = 0.0007; **Supplementary Fig. 13d**). This suggests that, in addition to repressing neurogenic competence throughout life, *Nfia/b/x* act to repress ectopic generation o fnon-hypothalamic cell types.

As in controls, *Nfia/b/x-*deficient TDNs were broadly distributed across the mediobasal hypothalamus (**Fig. 5f,g**), and the spatial arrangement of TDN subclasses was maintained with age: subclasses that lay more ventrally or more dorsally along the ventricle wall at one age did so at every age (18 subclasses with at least 10 TDNs at each age; rank correlation of subclass medians between ages, Spearman rho = 0.54 to 0.83, *P* ≤ 0.03), and lateral distance from the third ventricle did not change with age in any of the 18 subclasses (linear mixed model with section as a random effect, Benjamini–Hochberg adjusted *P* > 0.05; **Supplementary Table 17**). All subclasses lay more ventrally along the wall at P180 than at P45, significantly so in 4 of 18 (adjusted P < 0.05); because each age is represented by one animal, this shift cannot be separated from variation between animals.

### Extensive divergence in gene expression between *Nfia/b/x*-deficient TDNs and subtype-matched hypothalamic neurons

The increased levels of tanycyte-derived neurogenesis seen in *Nfia/b/x*-deficient mice allowed for higher-resolution comparisons, revealing that mutant TDNs frequently differ from subtype-matched control TDNs and non-TDN hypothalamic neurons in the expression of neuropeptides, hormone receptors, synaptic proteins, and neurotransmitter biosynthetic enzymes.

In the ARH, many mutant GABAergic TDN subtypes showed reduced expression of *Gad1*, *Pomc*, and *Esr1*, and elevated *Pdyn*, *Lepr*, and *Th*, while *Rims3*, *Calb2*, and *Cntnap4*, whose loss impairs synaptic development and transmission in other contexts, were consistently downregulated (**Supplementary Fig. 14a–c, Supplementary Fig. 15a–c, Supplementary Tables 18 and 19,** and, for the direct comparison with wildtype, **Supplementary Tables 20 and 21**). GABAergic TDNs of the DMH showed reduced *Gad1*/2 and increased *Grik3*, *Lepr*, and *Pdyn*; Prdm13 TDNs additionally expressed higher *Cntnap5b* and *Cbln4* and lower *Nos1* and *Cntnap4*, whereas Foxd2 TDNs resembled their GFP-negative counterparts apart from *Kctd8* and *Calb2* (**Supplementary Fig. 14d–f,h**). Mutant glutamatergic TDNs in the ARH, VMH, and DMH generally resembled subtype-matched non-TDNs but consistently showed reduced *Slc17a6*, suggesting altered excitatory neurotransmission, alongside subtype-specific differences such as increased *Grik3* and *Lepr* in ARH-PVp and VMH Fezf1 TDNs and higher *Sorcs3* and *Plch1* in VMH Nr5a1 and DMH Nkx2-4 TDNs (**Supplementary Fig. 14g,i,j,** and **Supplementary Fig. 15d–f**). Marker genes for each TDN and endogenous neuron subclass in both genotypes, together with the confidence of each subclass assignment, are summarized in **Supplementary Table 22**. In *Nfia/b/x-*deficient mice, genes higher in TDNs were likewise enriched for neuronal differentiation and fate commitment terms when tested against the panel (**Supplementary Fig. 16a,b**).

### Tanycyte-derived neurons remain close to the third ventricle

We next asked whether TDNs take up the positions of the endogenous neurons whose identities they acquire, using all sections that contained at least one TDN (**Fig. 6**). The most abundant TDN subclass, ARH-PVp Tbx3 GABA, is shown at tuberal and premammillary levels as an example (**Fig. 6a**). Positions are shown for 11 tuberal and premammillary subclasses; immature and other/misplaced TDNs were excluded because they have no hypothalamic home nucleus, and the correlations below include every mature hypothalamic subclass with at least 20 TDNs in TKO and 8 in controls. TDNs and endogenous neurons of the same subclass occupied similar rostrocaudal and dorsoventral levels in most subclasses (**Supplementary Fig. 17b, Fig. 6a,b**), and in both genotypes the dorsoventral order of TDN subclasses along the ventricle matched that of their endogenous counterparts (Spearman rho = 0.60 across 19 subclasses in TKO and rho = 0.83 across 6 subclasses in controls, both P < 0.001 by permutation of subclass labels among TDNs within sections; **Supplementary Fig. 17a**). However, TDNs lay closer to the third ventricle than endogenous neurons of the same subclass, most clearly in TKO (**Fig. 6c,e**), were found less often in their home nuclei (**Fig. 6f)**, and had fewer neighbors of their own subclass in both genotypes (significant in 3 of 11 control and 9 of 11 TKO subclasses; **Fig. 6g**). Control and TKO TDNs differed little in this respect, but TKO TDNs were far more often surrounded by other TDNs (15 to 41% of neighbors versus 0 to 6% in controls, significant in 7 of 11 subclasses), consistent with their clustered production near the ventricle.

**Figure 6:**
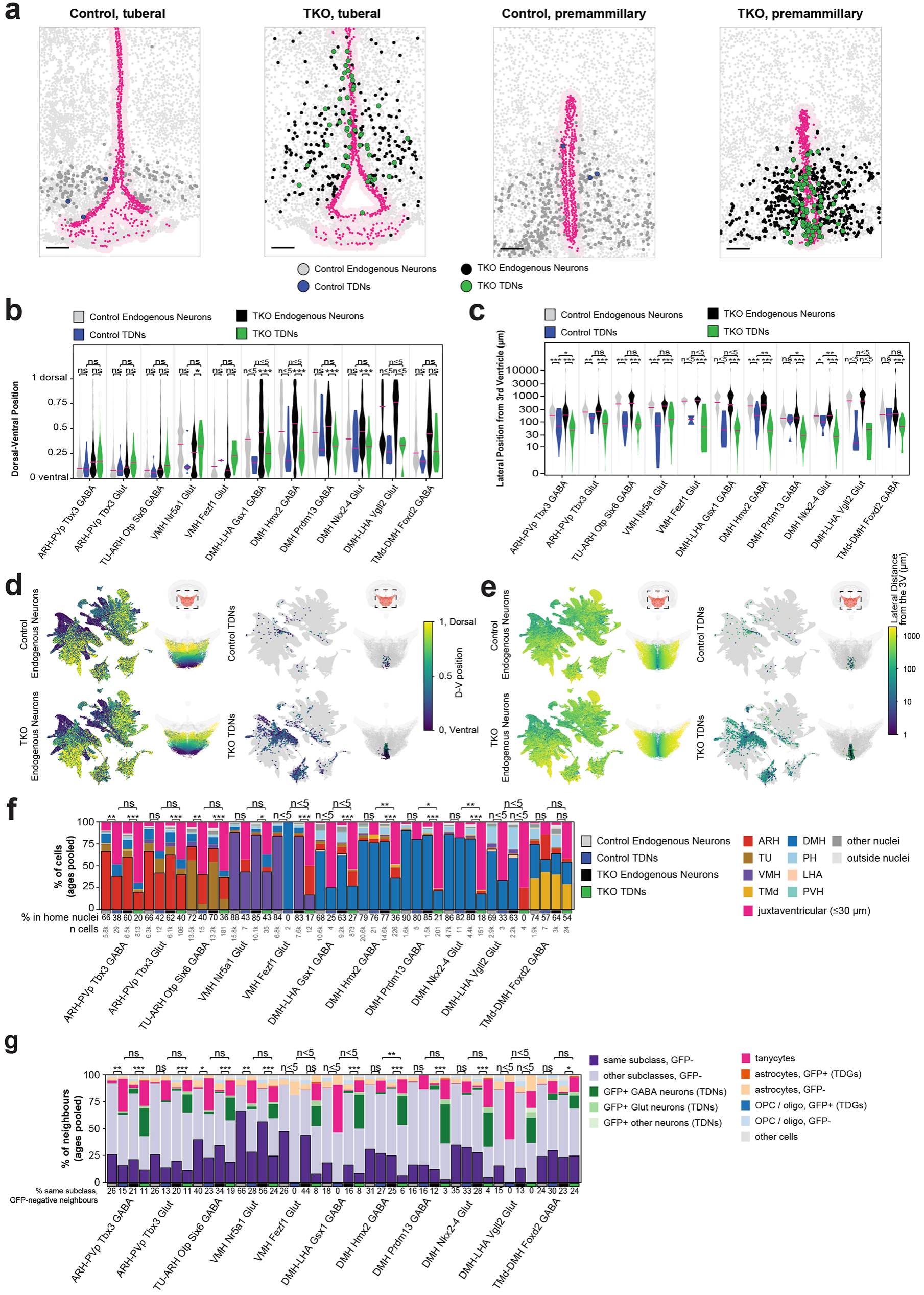
Position, nucleus occupancy and neighbors of tanycyte-derived neurons compared with endogenous neurons of the same subclass. **a**, positions of ARH-PVp Tbx3 Gaba neurons in representative coronal sections at tuberal and premammillary levels (CCF coordinates shown) from control and TKO mice; endogenous neurons of this subclass and TDNs assigned to it are coloured as in b, over all other cells (light grey). Scale bars, 400 µm. **b**, position along the wall of control (light gray) and TKO (black) endogenous neurons and control (blue) and TKO (green) TDNs of each subclass; violins, all cells; bars, medians. Rank correlation of these medians with those of endogenous neurons, **Supplementary Fig. 17a**. c, as in b for lateral distance from the third ventricle (µm, log scale). d, e, UMAP of control (top) and TKO (bottom) neurons colored by wall position (d) and lateral distance (e); endogenous neurons (left) and TDNs (right) over all neurons (gray). f, percentage of neurons of each subclass in its home nuclei (named in the subclass label), other nuclei, outside nuclei or juxtaventricular (within 30 µm of a tanycyte or ependymal cell); numbers, percentage in home nuclei. g, mean percentage of each neuron’s Delaunay neighbors by cell type and GFP; numbers, percentage of neighbors that are GFP− neurons of the same subclass. Only sections containing a TDN were analyzed; endogenous neurons are all GFP− neurons of the same subclass in those sections; ages pooled in b to g. Brackets compare TDNs with endogenous neurons of the same genotype (inner) and control with TKO TDNs (outer) by mixed models with likelihood ratio tests and Benjamini–Hochberg correction: linear (b, c) or binomial (f; g, same subclass neighbors, with distance from the wall as a covariate), with animal and section (and in g, cell) as random effects. Groups under 5 cells are labeled n<5 in b, c and f; in g they were tested with a Wilcoxon rank sum test on each cell’s fraction. ns, not significant; *P < 0.05; **P < 0.01; ***P < 0.001; ****P < 0.0001.

To ask whether these differences reflect where TDNs are located, we compared each TDN with endogenous neurons of the same subclass, in the same section and at the same distance from the ventricle wall. In the TKO, TDNs retained higher progenitor-like gene expression signatures (difference of 0.19 score units, adjusted P < 0.0001) than matched endogenous neurons, whereas their lower synaptic score relative to all endogenous neurons (−0.07, adjusted P < 0.0001) was no longer seen after matching (−0.007, adjusted P = 0.42; 22 sections, paired Wilcoxon test). Control TDNs showed the same progenitor differences (0.44; adjusted P = 0.0002; 15 sections) and a smaller synaptic difference that remained after matching (−0.12, adjusted P = 0.024). Within TDNs, progenitor scores fell and synaptic scores rose with distance from the wall (median Spearman rho −0.44 and 0.31), much more steeply than among endogenous neurons (|rho| ≤ 0.10; **Supplementary Fig. 17c**). The progenitor difference did not decline with age (0.18, 0.12 and 0.22 at P45, P90 to P100 and P180 in the TKO; Kruskal–Wallis adjusted P = 0.097; **Supplementary Fig. 17d**). To exclude transcripts from neighboring wall cells, we repeated the comparison using only TDNs and matched endogenous neurons with no tanycyte or ependymal cell among their 15 nearest cells. The progenitor difference remained in both genotypes (control, 0.39, adjusted P = 0.002, 11 sections; TKO, 0.09, adjusted P < 0.0001, 20 sections), although it was halved in TKO. The progenitor-like gene expression signature of TDNs is not explained by their position or by transcripts from neighboring wall cells and persists with age, whereas much of their deficit in expression of genes encoding synaptic proteins reflects their proximity to the ventricle.

### Tanycyte-derived neurons from young and adult mice differ in intrinsic excitability and synaptic activity

We performed whole-cell patch-clamp recordings on parenchymal GFP-positive cells in acute brain slices from young and adult control (P17-P18 and P70-P98) and TKO mice (P15-P19 and P86-P97)^15^ induced with tamoxifen at P3-P5. In control mice, the proportion of GFP-positive TDCs showing neuronal-like spiking responses fell from 71% in young individuals (22 of 31 cells) to 31% in adults (8 of 26 cells), a significant age-dependent decline (**Fig. 7a**; **Supplementary Fig. 18a–c**). This pronounced age-dependent difference was not observed in the TKO, where 89% of young (17 of 19 cells) and 100% of adult TDCs (18 of 18 cells) were spiking neurons (**Fig. 7a**).

**Figure 7.**
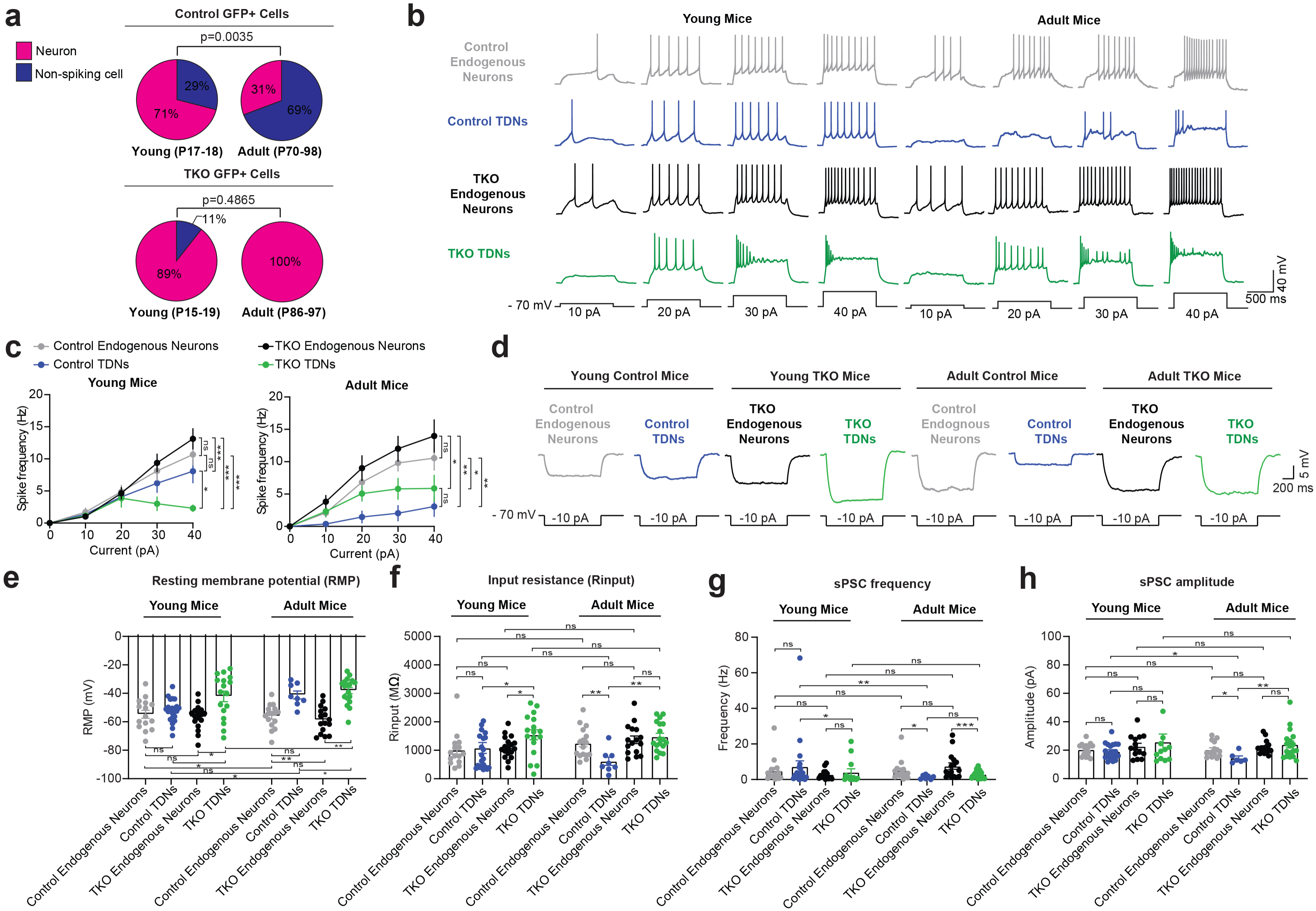
| Tanycyte-derived neurons from young and adult mice differ in intrinsic excitability and synaptic activity. **a**, Percentage of recorded GFP^+^ cells firing action potentials in acute hypothalamic slices from young and adult control and *Nfia/b/x*-deficient (TKO) mice (young control, 71%, 22 of 31 cells, 5 mice; adult control, 31%, 8 of 26 cells, 7 mice; *P* = 0.0035; young TKO, 89%, 17 of 19 cells, 5 mice; adult TKO, 100%, 18 of 18 cells, 6 mice; *P* = 0.4865; two-sided Fisher’s exact test). **b**, Representative voltage responses to depolarizing current steps in spiking control endogenous neurons, control tanycyte-derived neurons (TDNs), TKO endogenous neurons and TKO TDNs from young and adult mice. **c**, Current–spike frequency relationships in young (*n* = 15, 22, 14, 13 cells) and adult (*n* = 15, 8, 16, 18 cells) mice for control endogenous neurons, control TDNs, TKO endogenous neurons and TKO TDNs, respectively. **d**, Representative voltage traces in response to hyperpolarizing current steps across ages, genotypes and neuronal populations. **e–h**, Resting membrane potential (RMP; **e**), input resistance (*R*_input_; **f**), spontaneous postsynaptic current (sPSC) frequency (**g**) and sPSC amplitude (**h**) across the four neuronal populations in young and adult mice. Sample sizes (young control endogenous neurons, young control TDNs, young TKO endogenous neurons, young TKO TDNs, adult control endogenous neurons, adult control TDNs, adult TKO endogenous neurons, adult TKO TDNs): **e**, *n* = 15, 22, 17, 17, 16, 8, 16, 18; **f**, *n* = 15, 22, 18, 17, 16, 8, 16, 18; **g**, *n* = 15, 21, 14, 13, 15, 7, 16, 18; **h**, *n* = 15, 20, 14, 12, 15, 6, 16, 18 cells. Data points represent individual cells; bars and error bars indicate mean ± s.e.m. Pairwise comparisons in **c** and **e–h** were performed using two-sided Mann–Whitney *U* tests. Exact *P* values and group means are provided in the Source Data. ns, not significant; \**P* < 0.05; \*\**P* < 0.01; \*\*\**P* < 0.001; \*\*\*\**P* < 0.0001.

We next compared the intrinsic properties of spiking TDNs with neighboring GFP-negative (endogenous) neurons from the same acute brain slices (**Fig. 7b,d**; **Supplementary Fig. 18d,e**). Resting membrane potential did not differ between young control TDNs and GFP-negative neurons (*n* = 22 and *n* = 15; *P* = 0.5260; **Fig. 7e**), but adult control TDNs were about 15 mV more depolarized (−41.2 ± 2.8 mV versus −56.0 ± 2.1 mV; *n* = 8 and *n* = 16; *P* = 0.0004). In the TKO, TDNs were similarly depolarized at both ages (young, −42.1 ± 3.7 mV, *P* = 0.0053; adult, −38.1 ± 2.2 mV, *P* < 0.0001; **Fig. 7e**).

Input resistance was comparable between young control TDNs and GFP-negative neurons (*P* = 0.7689; **Fig. 7f**; **Supplementary Fig. 18f**) but was halved in adult control TDNs (612.6 ± 144.0 MΩ versus 1249.4 ± 131.8 MΩ; *P* = 0.0022). In the TKO mice, input resistance was higher in young TDNs than in GFP-negative neurons (*P* = 0.0238) and did not decline with age (adult, *P* = 0.4794; **Fig. 7f**).

We next examined action potential firing in response to current injection (**Fig. 7c**; **Supplementary Fig. 18g,h**). In young mice, TDNs (*n* = 13) in the TKO fired less action potentials than genotype-matched GFP-negative neurons (*n* = 14, *P* < 0.0001) and also than those (*n* = 15, *P* < 0.0001) in control mice,whereas the GFP-negative neurons (*n* = 15) and TDNs (*n* = 22) showed similar firing frequency in control mice (*P* = 0.5215). In adults the pattern differed: control TDNs (*n* = 8) showed broadly suppressed firing relative to matched GFP-negative neurons (*n* = 15, *P* = 0.0008); **Fig. 7c**; **Supplementary Fig. 18h**). Adult TDNs in the TKO (*n* = 18) fired action potentials at a comparable rate to TDNs (*n* = 8) in wild-type mice (*P* = 0.4308) but significantly less than GFP-negative neurons (*n* = 16) in TKO mice (*P* = 0.0049; **Fig. 7c**).

Finally, we assessed synaptic integration by recording spontaneous postsynaptic currents (sPSCs) (**Supplementary Fig. 18i**). In young mice, neither sPSC frequency nor amplitude differed between TDNs and matched GFP-negative neurons in either genotype (control, *P* = 1.0000 and *P* = 0.5048; TKO, *P* = 0.2967 and *P* = 0.6996; **Fig. 7g,h**; **Supplementary Fig. 18j,k**). In adults, control TDNs showed significantly lower sPSC frequency (*P* = 0.0136) and amplitude (*P* = 0.0175) than matched GFP-negative neurons (**Supplementary Fig. 18j,k**). Adult TDNs in the TKO also received less frequent input (*P* = 0.0324; **Fig. 7g**), but their sPSC amplitude was unchanged (*P* = 0.9450), indicating that the reduced frequency could be due to reduced number of functional synapses and/or decreased release probability at presynaptic sites (**Fig. 7h**). Control TDNs therefore approach the properties of endogenous neurons in young mice but fail to keep pace as the animal matures.

Comparing control and TKO TDNs directly, TDNs in the TKO mice were more depolarized (*P* = 0.0132; **Fig. 7e**) and had a higher input resistance (*P* = 0.0282; **Fig. 7f**) in young mice, and in adults a markedly higher input resistance (*P* = 0.0004) – reversing the age-related decline seen in control TDNs (**Fig. 7f**) – and larger sPSC amplitudes (*P* = 0.0091; **Fig. 7h**). This indicates that *Nfia/b/x* deficiency prevents the age-dependent reduction in membrane property and synaptic transmission seen in TDNs.

Taken together, these results indicate that wildtype TDNs become progressively less excitable and less synaptically integrated with age, whereas, TKO TDNs continue to retain a high input resistance and normal synaptic current amplitude into adulthood, but remain depolarized and fire less than neighboring endogenous neurons at both ages.

## Discussion

Our findings demonstrate that postnatal hypothalamic neurogenesis recapitulates key aspects of embryonic neuronal subtype specification without fully recapitulating functional maturation. Both wild-type and *Nfia/b/x*-deficient tanycytes generate neurons that acquire the molecular identities of established hypothalamic neuronal subtypes, including expression of subtype-specific neurotransmitters, neuropeptides and hormone receptors. The majority of tanycyte-derived neurons (TDNs) are GABAergic and localize to the arcuate, dorsomedial and tuberal hypothalamus, while smaller populations of glutamatergic TDNs are enriched in the ventromedial hypothalamus. The relative dorsoventral positions of TDN subclasses along the third ventricle broadly correspond to those of their embryonically-generated counterparts, suggesting that mechanisms governing regional neuronal subtype specification remain active in the postnatal hypothalamus.

Despite acquiring appropriate subtype identities and regional distributions, TDNs differ from embryonically generated neurons in their local anatomical organization, transcriptional profiles and physiological properties. TDNs remain preferentially localized near the third ventricle, are less frequently found within their corresponding hypothalamic nuclei and have fewer neighboring neurons of the same subclass. Proximity to the ventricle may contribute to their distinct transcriptional properties: matching TDNs and endogenous neurons by distance from the ventricular wall largely eliminates differences in synaptic gene expression in *Nfia/b/x*-deficient mice, but not differences in expression of progenitor-enriched genes. The latter also persist after excluding neurons immediately adjacent to tanycytes and ependymal cells, suggesting that they represent a distinctive feature of TDNs rather than simply reflecting their anatomical location or contamination by transcripts from neighboring cells. These transcriptional differences are accompanied by pronounced physiological differences that emerge with age. While wild-type TDNs are broadly similar to neighboring hypothalamic neurons in young mice, they exhibit more depolarized resting membrane potentials, reduced input resistance, diminished excitability and reduced synaptic input in adulthood. The persistence of TDN populations over many months suggests that these properties reflect an altered or incomplete trajectory of neuronal maturation, although age-dependent deterioration of neuronal function cannot be excluded. Together, these findings establish that acquisition of hypothalamic neuronal subtype identity is insufficient to ensure appropriate local positioning or functional maturation.

Loss of *Nfia/b/x* in tanycytes substantially increases neuronal production and alters both the identities and physiological properties of their neuronal progeny. Although most *Nfia/b/x*-deficient TDNs acquire hypothalamic neuronal identities, a small population resembles neuronal subtypes not normally found in the mediobasal hypothalamus, including midbrain dopaminergic and lateral septal neurons.

These findings raise the possibility that NFI transcription factors constrain not only the neurogenic competence of tanycytes but also the range of neuronal identities that their progeny can acquire. However, the rarity of wild-type TDNs may have prevented detection of these ectopic neuronal subtypes under basal conditions. Loss of *Nfia/b/x* also prevents the age-associated reductions in input resistance and spontaneous postsynaptic current amplitude observed in wild-type TDNs, although mutant TDNs remain depolarized, exhibit reduced excitability and receive less frequent synaptic input than neighboring endogenous neurons in adulthood. Enhanced neurogenesis therefore preserves some aspects of neuronal function without fully overcoming deficits in neuronal maturation, and may relax constraints on regional subtype specification. Because *Nfia/b/x* are deleted in both tanycytes and their progeny, it remains unclear whether these phenotypes reflect altered progenitor competence, changes in the subsequent differentiation of TDNs, or both.

Several limitations of this study must be mentioned. Our spatial transcriptomic analyses used a targeted gene panel enriched for hypothalamic cell type markers, potentially overlooking other transcriptional differences between TDNs and embryonically generated neurons. Furthermore, the limited representation of immature neuronal populations in reference atlases may complicate the assignment of TDNs to specific neuronal subtypes, particularly those not normally found in the hypothalamus. The small number of animals analyzed by spatial transcriptomics also limits our ability to distinguish age-dependent changes from interindividual variation. Electrophysiological comparisons were made between TDNs and neighboring neurons rather than molecularly matched neuronal subtypes, while spatial proximity alone cannot establish synaptic connectivity. Finally, although our findings identify molecular and physiological differences that may influence the contributions of TDNs to hypothalamic circuitry, their behavioral and physiological functions remain to be directly established.

More broadly, the distinct properties of TDNs raise the question of whether they simply represent neurons that have failed to fully mature or a specialized form of postnatally-generated neuron that is adapted to the physiological demands of hypothalamic circuits. In contrast to canonical adult neurogenic niches such as the dentate gyrus or olfactory bulb, where large numbers of newborn neurons are continuously generated and integrated, tanycyte-derived neurogenesis produces a small, spatially restricted population of neurons that retain distinctive molecular and physiological features. One possibility is that these properties align with the unique computational demands of hypothalamic circuits, which integrate slow-changing hormonal, metabolic, and circadian signals rather than encoding more rapid processes related to sensation, navigation, or memory recall^23,24^. Neurons with high firing thresholds and sparse connectivity are well suited to such functions, integrating convergent or sustained inputs rather than responding rapidly to transient ones^25,26^, a profile shared by many hypothalamic neurons^27,28^. Their persistent expression of progenitor-enriched genes in TDNsmay also confer distinctive forms of cellular plasticity^29,30^. Situated near the third ventricle and median eminence, and interfacing with the neuroendocrine system, TDNs may function as conditional relays, selectively engaging under sustained stimuli to perform thresholding and gating computations that stabilize homeostatic outputs^31,32^.

These possibilities are particularly intriguing given the anatomical proximity of TDNs to interfaces between the hypothalamus, cerebrospinal fluid and peripheral circulation, and the established roles of tanycytes in metabolic, neuroendocrine and seasonal regulation³¹–³⁷. However, previous studies manipulating tanycytes or their signaling³⁸,³⁹ do not resolve the specific contributions of their neuronal progeny. Selective manipulation of TDNs will be required to determine whether their distinctive properties constrain their physiological function or enable them to make unique contributions to hypothalamic plasticity. From a regenerative perspective, our findings highlight the need to distinguish the mechanisms governing neuronal production, subtype specification, anatomical integration and functional maturation when attempting to recruit endogenous neural progenitors to modify established neural circuits.

In conclusion, tanycyte-derived neurons are transcriptionally and physiologically distinct from embryonically generated hypothalamic neurons despite sharing subtype identity and residing in the same regions. Tanycytes, which regulate feeding, seasonal plasticity, blood-brain barrier permeability, and neurohormone release^33–37^, are strategically positioned to influence hypothalamic physiology.

However, their dispensability for survival, as shown by mild phenotypes following tanycyte ablation or leptin signaling disruption^38,39^, suggests a modulatory rather than essential role. Manipulating tanycyte properties to enhance postnatal neurogenesis may therefore be well tolerated, and the large increase in neurogenesis seen after *Nfia/b/x* loss raises the possibility of pairing enhanced neurogenesis with targeted differentiation and maturation to modulate hypothalamic circuits disrupted in disorders of metabolism and homeostasis. By defining both the distinct properties, regulatory mechanisms, and the potential of postnatal hypothalamic neurogenesis, our findings establish a conceptual framework for understanding how limited neuronal addition may contribute to hypothalamic plasticity across the lifespan.

## Methods

### Ethics statement

Approval for all experimental procedures was obtained in advance from the Institutional Animal Care and Use Committee (IACUC) at Johns Hopkins School of Medicine under protocol number MO22M22.

### Mouse Breeding and Husbandry

All mice were accommodated in a pathogen-free facility under controlled climate conditions, following a 14-hour light and 10-hour dark cycle. *RaxCreER^T2^;CAG-lsl-Sun1-GFP-Myc* were generated by breeding *RaxCreER^T2^* (Jackson laboratory, stock no. 025521) mice to *CAG-lsl-Sun1-GFP-Myc* (Jackson laboratory, stock no. 021039)^40,41^. *RaxCreER^T2^;Nfia^lox/lox^;Nfib^lox/lox^;Nfix^lox/lox^;CAG-lsl-Sun1-GFP-Myc* were generated by breeding *RaxCreER^T2^;CAG-lsl-Sun1-GFP-Myc to Nfia^lox/lox^;Nfib^lox/lox^;Nfix^lox/lox^;CAG-lsl-Sun1-GFP-Myc* mice^15,42–44^. To label tanycytes and tanycyte-derived cells, CRE-recombinase was induced in mice at postnatal day three to five (P3/P4/P5) were injected by intraperitoneal (i.p.) injections with free-base tamoxifen (50mg/kg, Sigma T5648) dissolved in corn oil (Sigma C8267). Mouse lines, *RaxCreER^T2^;CAG-lsl-Sun1-GFP-Myc* and *RaxCreER^T2^;Nfia^lox/lox^;Nfib^lox/lox^;Nfix^lox/lox^;CAG-lsl-Sun1-GFP-Myc* were generated in the laboratory for our previous study^15^.

### Hypothalamic gene panel selection for Xenium spatial transcriptomics

To create a comprehensive reference atlas of the postnatal mouse hypothalamus for cell type–specific probe selection, we integrated previously published single-cell and single-nucleus datasets spanning five postnatal ages (P16–P360) from whole hypothalamus, including wildtype and *Nfia/b/x*-deficient tanycytes and TDNs^8,15,21,45^. This combined dataset of 418,527 cells was used to train an unsupervised scVI^46^ model to capture biological variation across developmental stages. We refined the atlas using MapMyCells^20–22^ hierarchical mapping, manual curation, and filtering of low-confidence cells, then cross-validated cell identities by assigning Allen Brain Atlas consensus annotations (**Supplementary Table 1 and 2)**. This curated resource was ultimately used to design a custom Xenium Hypothalamic Panel, comprising 100 genes combined with the 10x Genomics Mouse Brain Panel for a total of 347 genes (**Supplementary Table 5**). This panel effectively identifies all major neuronal hypothalamic cell types and incorporates candidate genes, including transcription factors implicated in regulating quiescence and neurogenesis. Our use of the Cre-dependent reporter, *CAG-lsl-Sun1-GFP-Myc*, prompted the inclusion of a custom Xenium probe for *GFP* mRNA tailored to detect tanycyte-derived cells within each dataset. We have previously used this gene panel to spatially resolve hypothalamic cell types^12^.

### Tissue preparation and Xenium spatial transcriptomics

The euthanasia methods employed adhere to the recommendations outlined in the American Veterinary Medical Association (AVMA) Guidelines for the Euthanasia of Animals. Every effort was made to minimize pain and discomfort to the animals. Mice were anesthetized with 1 mL of tribromoethanol/Avertin followed with transcardial perfusion of 1x Phosphate Buffer Saline (PBS) to remove blood from the brain tissue. Fresh frozen samples were prepared by flash freezing dissected brains in Optimal Cutting Temperature (OCT) – embedding compound following the 10x Genomics Xenium Fresh Frozen Tissue preparation protocol (CG000579). Fresh-frozen tissue sections (10-13µm) were placed onto cold (–20°C) Xenium slides, fixed and permeabilized following the 10x Genomics Xenium fixation and permeabilization protocol (CG000581). To prepare paraformaldehyde fixed samples or fixed-frozen, anesthetized mice were transcardially perfused with 2% paraformaldehyde in 1x PBS followed by an overnight post-fixation in 2% paraformaldehyde in 1x PBS. Fixed brains were dehydrated in the 30% sucrose in 1x PBS until they sank then embedded in OCT. Free-floating sections (10-13µm) were prepared from fixed-frozen samples and placed onto Xenium slides. Xenium slides with tissue samples were then processed following the 10x Genomics Xenium *in situ* Gene Expression protocol (CG000582 or CG000749). Some samples were processed with the 10x Genomics Xenium multimodal cell segmentation kit (CG000749). Xenium slides were then loaded on the Xenium analyzer for imaging and cell segmentation.

### Immunofluorescence, microscopy and integration of immunohistochemistry images with Xenium transcripts

After Xenium imaging, slides were washed twice with 1x PBS followed by incubation with a blocking buffer (0.4% Triton X-100, 10% Horse Serum in 1x PBS) for 2 hours at room temperature. For GFP, HuC/D, and NeuN immunostaining, slides were incubated with primary antibodies: chicken anti-GFP (1:400), mouse anti-HuC/D (1:200), and mouse anti-NeuN (1:200), in blocking buffer overnight at 4°C. Subsequently, slides were washed twice for 5 minutes with 1x PBS and then incubated with secondary antibodies: Goat anti-Chicken (1:1000) and Goat anti-Mouse (1:1000) in blocking buffer for 1 hour at room temperature. Following this, slides were washed twice for 5 minutes with 1x PBS and incubated with DAPI (1:1000) in 1x PBS for 5 minutes. Finally, mounting media was added to sections, and coverslips were applied. Slides were imaged using the Zeiss Axio Observer with Apotome III Microscope (Objective lens: 20x, 0.8 NA). To integrate immunofluorescence images with Xenium transcripts, images were converted to .ome.tiff files using Qupath followed by using cell nuclei (DAPI) to identify anchor points (50-100 anchor points) between immunofluorescence and Xenium images using Xenium Explorer v3^47,48^. Once alignment was optimal, GFP-positive/DAPI-positive cells were selected and their cell barcodes were used to annotate GFP-positive cells in the Xenium data.

### Xenium datasets processing and annotation

Using Seurat v5.0.1^49^, Xenium output files containing transcript location data, cell x gene matrix, cell segmentation and cell centroid information were used to generate Seurat objects. Each Xenium dataset was processed to remove cells containing zero transcriptions followed by logNormalization and scaling of the data using SCTransform^50^. Next, each field of view (fov) was cropped to retain only cells within mediobasal hypothalamus for all sections. Seurat objects were converted to annadata and were annotated using MapMyCells^20–22^ hierarchical nearest cluster centroid mapping based on correlation to provide cell type taxonomy for each cell. After 100 iterative rounds for each taxonomy level, cells were assigned a class and subclass identity along with a confidence score (bootstrapping probability). The combined Xenium atlas was filtered to retain only cells with a subclass bootstrapping probability of >0.6 (60% confidence), with exception to the P90 dataset and all GFP-positive cells where all cells were retained. This number was carefully chosen to account for poorly segmented cells especially along the third ventricle that would have been filtered with subclass bootstrapping probability <0.6.

### Single-cell/single-nucleus RNA sequencing processing, integration, mapping of cell-type taxonomy, quality control, and analysis for reference RNA-seq atlas

Sequencing data in fastq format originating from raw scRNA-seq, snRNA-seq, and/or Seurat objects were acquired from the Gene Expression Omnibus under the accession codes: GSE132355, GSE160378, GSE188646, and GSE246717. These sequencing files underwent preprocessing using the 10x Genomics Cell Ranger pipeline, employing default parameters. Subsequently, the data was aligned to a custom reference genome, which included the *CAG-lsl-Sun1-GFP* transgene added to the mm10 genome (refdata-cellranger-mm10-1.2.0). The resulting Cell Ranger matrix files served as inputs for downstream bioinformatic analyses. Seurat v5^49^ was employed to process the matrix files. Cells with a minimum of 500 detected genes were retained, and the data was logNormalized in preparation for subsequent bioinformatic analyses.

Deep learning approaches such as scVI which utilize a nonlinear variational autoencoder have shown to provide robust integration performance to correct for biological complexity and batch effects across datasets^51,52^. In our case, we opted for scvi-tools (v.0.19.0)^46^ integration due to the temporal architecture of the RNA-seq reference atlas along with the high-degree of cell-type heterogeneity across all timepoints.

Similarly, Seurat objects of the reference RNA-seq atlas were converted to annadata and were annotated using MapMyCells hierarchical nearest cluster centroid mapping based on correlation to provide cell type taxonomy for each cell^20–22^. After 100 iterative rounds for each taxonomy level, cells were assigned a class and subclass identity along with a confidence score (bootstrapping probability). The combined reference RNA-seq atlas was filtered to retain only cells with a subclass bootstrapping probability of >0.8 (80% confidence), leaving 418,527 cells: 270,033 cells^15,21^, 59,157 FACS-sorted GFP-positive cells from control and *Nfia/b/x*-deficient mice^15^, 37,739 nuclei^45^, 30,681 cells^8^ and 20,917 nuclei from *Nfia/b/x*-deficient whole hypothalamus. To visualize the annotated dataset, uniform manifold approximation and projection (UMAP)^53^ embeddings were computed using embeddings produced by scVI.

Differential gene expression (DEG) analysis was performed with a minimum log2 fold change threshold of 0.25 and using only genes that overlap within our Xenium gene panel. This analysis was performed at both class and subclass taxonomic level for our reference hypothalamic RNA-seq atlas, as well as, for GFP-positive cells. Results from these analyses are summarized and provided as data tables (**Supplementary Table 1-5**).

### Gene imputation, mapping of cell type taxonomy and integration

Gene expression values from the reference atlas were imputed onto each Xenium dataset with Seurat v5^49^. The 5,000 most variable genes of the reference were combined with the 347 Xenium panel genes (5,034 unique genes; **Supplementary Table 1**), and FindTransferAnchors with canonical correlation analysis was used to co-embed each Xenium dataset with the reference^54^. Expression of the 5,034 genes was then transferred from the reference to the Xenium cells, separately for each class and, where needed, each subclass. After imputation, the reference and Xenium datasets were merged (2,416,465 cells), the 5,034 genes were scaled, and principal component analysis was run with 100 components. Because of the dataset size, the atomic sketch workflow of Seurat v5 was used with BPCells v1.0^55^: Harmony v1.2.0^56^ was run on the sketched cells to integrate them across samples and technologies^57^, and the integrated embedding was projected onto every cell. For the separate neuronal and non-neuronal atlases (**Supplementary Figs 4 and 6**), neighbors and Louvain clusters^58^ were computed on the top 50 Harmony dimensions. The UMAP in **Fig. 1** shows 1,642,004 cells (the 354,714 control reference cells and 1,287,290 control Xenium cells). It was built from the top 30 dimensions of the projected Harmony embedding with RunUMAP (uwot, cosine distance), and clusters were found with FindNeighbors and FindClusters at resolution 0.8 on the same dimensions. Lineage traced cells (Xenium GFP-positive control cells and the sorted scRNA-seq TDCs^15^ are shown on the same embedding.

Anterior-posterior level. Each section was placed along the anterior-posterior axis by matching its neuronal subclass composition to the Allen whole mouse brain MERFISH atlas^22^, registered to the Allen Mouse Brain Common Coordinate Framework^59^, and fitting a line through the sections of each stack. Levels are reported in mm from bregma, taken as 5.4 mm in the Common Coordinate Framework, and are approximate.

Cell type similarity. Similarity between cell populations was measured with MetaNeighbor^60^ which trains a classifier on one dataset and scores how well it recovers the matching population in another from a shared nearest neighbour network, reported as the area under the receiver operating characteristic curve (AUROC). Each population was tested against all others, using the genes shared by the two datasets being compared.

### Tanycyte-derived neuron and glia quantification

Cell type abundance for per section as TDNs or TDGs as a percentage of all cells, so that control and TKO share a denominator. Control and TKO were compared only at matched ages (P45 with P45, P90 with P100, P180 with P180), with 7, 6 and 7 control and 8, 6 and 8 TKO sections. At each age, sections were compared with a two sided Wilcoxon rank sum test with Benjamini–Hochberg correction across ages. Across ages, genotype was tested with a binomial generalized linear mixed model (cells of the group out of all cells in a section, with genotype and age as fixed effects and animal and section as random effects), compared with the model without genotype by a likelihood ratio test. Changes in TDN subclass composition with age in *Nfia/b/x*-deficient mice were tested for each subclass with at least 20 TDNs with a binomial generalized linear mixed model (lme4)^61^ of subclass TDNs out of all TDNs per section, with age as a fixed effect and section as a random effect; the age effect was tested by a likelihood ratio test and P values were corrected across subclasses by the Benjamini–Hochberg method. Because each age is represented by one animal, age and animal effects cannot be separated.

### Differential expression

To compare TDNs with subtype matched GFP negative neurons, GFP negative neurons were downsampled within each subclass: to the number of TDNs of that subclass in control mice, and to five per TDN in *Nfia/b/x*-deficient mice (all were kept when fewer were available). The downsampled data were normalized and variance stabilized with SCTransform^50^, and differentially expressed genes were identified with the presto^57^ implementation of the Wilcoxon rank sum test, with a minimum log2 fold change of 0.25, a minimum of 20% of cells expressing the gene and Benjamini–Hochberg adjusted *P* < 0.05. Because the sampling ratios differ, numbers of significant genes are not directly compared between genotypes. *GFP* was excluded because it defines TDNs. Markers acquired by TDNs and by endogenous neurons were found by testing each group against TDGs on log normalized Xenium counts with the same thresholds. Markers found in both TDNs and their subtype matched endogenous neurons were considered common, and markers specific to either group were considered divergent. Dot plots show z scored mean expression and the percentage of cells expressing each gene. Violin plots show log normalized expression in cells pooled across ages, compared with a two-sided Wilcoxon rank sum test.

### Gene Ontology Enrichment

Gene Ontology biological process enrichment used clusterProfiler^62^ enrichGO with org.Mm.eg.db^63^ gene symbols, Benjamini–Hochberg correction^64^ and terms of 10 to 500 genes. The universe was the Xenium panel, not the genome, because the panel was designed around hypothalamic cell type markers and a genome background would make any panel subset look enriched for neuronal terms. Input genes were those higher in a group (log2 fold change > 0.25, adjusted *P* < 0.05). Shared programs (**Fig. 3a**): genes shared by TDN and endogenous neuron markers against TDGs. No term reached adjusted *P* < 0.05 against the panel. Divergent programs (**Supplementary Fig. 16b**): genes higher in TDNs and genes higher in endogenous neurons, in control and TKO mice; the terms shown are the ten with the lowest adjusted *P* among genes higher in TKO TDNs. **Supplementary Figs. 10 and 11d,e,** made earlier in the analysis, used the whole mouse genome as background (enrichGO default universe; biological process terms, and cellular component terms in **Supplementary Fig. 10b**), with terms of 10 to 500 genes and Benjamini–Hochberg correction. Against a genome background, any subset of a targeted neuronal panel tends to appear enriched for neuronal terms, so these panels show which programs the genes belong to rather than enrichment beyond the panel.

### Position, nucleus occupancy and neighbors

All Fig. 6 analyses used only sections containing at least one TDN. Endogenous neurons were all GFP negative neurons of the same subclass in those sections, with no downsampling, and ages were pooled.

### Dorsal-Ventral and Lateral Distribution

In each section the wall was defined by tanycytes within 300 µm and ependymal cells within 150 µm of the midline; ependymal cells of the lateral ventricles were excluded. The wall axis was fitted to wall cells within 500 µm of the section center and oriented from ventral (arcuate nucleus and median eminence) to dorsal. Each cell was given a position along the wall (0, ventral end; 1, dorsal end) and a lateral distance from the third ventricle (distance across the fitted wall axis, µm).

### TDN Nuclei Position

Neurons within 30 µm of a tanycyte or ependymal cell were called juxtaventricular. Other neurons were assigned to nucleus territories built in celldega v0.29.0^65^ from endogenous marker neurons (alpha shapes with inverse alpha 150 µm, at least 15 marker cells per territory, pieces of at least 10 cells; GFP-positive cells never used). Home nuclei of a subclass were the nuclei named in the subclass label (for example TU and ARH for TU-ARH Otp Six6 GABA).

### TDN Neighbors

Neighbors were the cells joined to a neuron in a Delaunay triangulation of cell centroids, computed separately for each section with the deldir^66^ R package(Turner, R package). Edges longer than the 95th percentile of edge lengths in a section were removed, so cells across the ventricle or a tissue gap were not counted as neighbors. Neighbors describe proximity, not functional contact. Each comparison (TDNs against endogenous neurons of the same genotype, and control against TKO TDNs) used a mixed model with animal and section as random effects and a likelihood ratio test: linear for position and lateral distance, binomial for home nucleus occupancy and for same subclass neighbors (with log10 distance from the wall as a covariate for neighbors). *P* values were Benjamini–Hochberg corrected over the comparisons in a panel. Comparisons in which a group had fewer than 5 cells were not tested. Agreement between the order of TDN and endogenous subclasses along the wall was measured as the Spearman correlation of their medians across subclasses, with *P* from shuffling subclass labels among TDNs within sections.

### Cell state scores and distance matched comparison

Expression was normalized per cell as log1p(counts / total counts × 100) and each gene was z scored across all neurons of the same genotype (capped at ± 3). Progenitor, synaptic and immature neuron scores were the mean z score of non-overlapping panel gene sets (for example *Sox2*, *Rax*, *Id4* and *Fabp7*; *Syt1*, *Snap25*, *Unc13c* and *Cplx3*; *Dcx*, *Sox11*, *Neurod1* and *Stmn2*), each with at least 3 genes on the panel; scores were compared only within a genotype. Each TDN was matched to the 3 GFP negative neurons of the same subclass in the same section with the closest log10 distance from the wall (within 0.15 log10 units). Per section medians of TDNs were compared with those of matched endogenous neurons and of all endogenous neurons of the same subclasses by paired Wilcoxon signed rank tests over sections (sections with at least 5 cells per group; ages pooled), with Benjamini–Hochberg correction. Gradients with distance were measured as the Spearman correlation of each score with log10 distance within each section, tested against 0 with a Wilcoxon test, and change with age as the Kruskal–Wallis test of per section TDN minus matched differences across P45, P90 to P100 and P180. As a control for segmentation spillover, the matched comparison was repeated after excluding TDNs and matched endogenous neurons that had a tanycyte or ependymal cell among their 15 nearest cells.

### Brain slice preparation and cell type identification

To characterize the electrophysiological properties of tanycyte-derived cells and control neighboring neurons, acute brain slices were generated as previously described^15,67^. Young (P17-P18) and adult (P70-P98) *Rax-CreER;CAG-lsl-Sun1-GFP* mice (male and female) were anesthetized with isoflurane, decapitated, and the brains were rapidly removed and chilled in ice-cold sucrose solution containing (in mM): 76 NaCl, 25 NaHCO_3_, 25 glucose, 75 sucrose, 2.5 KCl, 1.25 NaH_2_PO_4_, 0.5 CaCl_2_, and 7 MgSO_4_; pH 7.3. Acute brain slices (300 μm) including the hypothalamus were prepared using a vibratome (VT-1200s, Leica) and transferred to warm (32-35°C) sucrose solution for 30 minutes for recovery. The slices were transferred to warm (32-34°C) artificial cerebrospinal fluid (aCSF) composed of (in mM): 125 NaCl, 26 NaHCO_3_, 2.5 KCl, 1.25 NaH_2_PO_4_, 1 MgSO_4_, 20 glucose, 2 CaCl_2_, 0.4 ascorbic acid, 2 pyruvic acid, and 4 L-(+)-lactic acid; pH 7.3, 315 mOsm, and allowed to cool to room temperature (RT). All solutions were continuously bubbled with 95% O_2_/5% CO_2_. For whole-cell patch-clamp recordings, slices were transferred to a submersion chamber on an upright microscope (Zeiss AxioExaminer, Objective lens: 5x, 0.16 NA and 40x, 1.0 NA) fitted for infrared differential interference contrast (IR-DIC) and fluorescence microscopy. Slices were continuously superfused (2-4 mL/min) with warm, oxygenated aCSF (32-34°C). Hypothalamic areas and cells were identified under a digital camera (Sensicam QE; Cooke) using either transmitted light or green fluorescence. Tanycytes were identified as GFP-positive cells located in the ependymal cell layer at the third ventricle. Tanycyte-derived cells were identified as GFP-positive cells located in the hypothalamic parenchyma but not in the ependymal cell layer. GFP-negative hypothalamic neurons in the hypothalamic parenchyma, among which were intermingled the sparse tanycyte-derived cells, were targeted as control, endogenous neurons. Data from TKO mice was previously reported^15^.

### Whole-cell recordings and analysis

Borosilicate glass pipettes (2-4 MΩ) were filled with an internal solution containing (in mM): 2.7 KCl, 120 KMeSO_4_, 9 HEPES, 0.18 EGTA, 4 MgATP, 0.3 NaGTP, 20 phosphocreatine (Na), pH 7.3, 295 mOsm. Whole-cell patch-clamp recordings were conducted through a Multiclamp 700B amplifier (Molecular Devices) and an ITC-18 (Instrutech) which were controlled by customized routines written in Igor Pro (Wavemetrics). The series resistance averaged 16.1 ± 6.4 MΩ SD (*n* = 62 neurons including TDNs and GFP-negative control neurons, all <37 MΩ), and was not compensated. The input resistance was determined by measuring the voltage change in response to a 1 s-long –10 pA hyperpolarizing current step. The current-spike frequency relationship was measured with a series of depolarizing current steps (1 s-long, 0-40 pA, 10 pA increments). Cells were held at –70 mV, and the current steps were applied from –70 mV for the current-spike frequency relationship test. For each current intensity, the total number of action potentials exceeding –10 mV generated during each step was measured and then averaged across the three trials. Spontaneous postsynaptic currents (sPSCs) were measured in voltage-clamp mode at –70 mV. sPSCs were recorded for 25 sec, and ∼134 events, on average, were recorded per cell. All signals were low-pass filtered at 10 kHz and sampled at 20 kHz for voltage traces and 100 kHz for series resistance and sPSCs measurements.Data from TKO mice was previously reported^15^.

### Electrophysiology data analysis and statistical testing

Data analysis was performed in Igor Pro (WaveMetrics), Excel (Microsoft), ImageJ (NIH), GraphPad Prism, and Minhee analysis^68^. Data are presented as the mean ± SEM unless otherwise noted. A Mann-Whitney U test was used to compare membrane properties and sPSCs data between cell types. The statistical difference in current-spike frequency relationships was tested by the interaction effect of repeated measure two-way ANOVA test. The sPSC events were automatically detected by Minhee analysis software with a 10 pA amplitude threshold^68^. In the figures, the statistical significance is expressed as follows: *p<0.05; **p<0.01; or ***p<0.001.

## Data availability

All the raw and processed Xenium datasets generated in this study have been deposited in the GEO database under accession GSE359614. The re-analyzed scRNA-seq datasets used in this study are available in the GEO database under accession code GSE132355, GSE160378, GSE188646, and GSE246717.

## Code availability

Codes used for sc/snRNA-seq and Xenium spatial transcriptomics analyses, along with raw and processed seurat objects are available at https://github.com/duncanleh/Xenium_TDN_paper.git.

## Author contributions

This study was conceived by L.H.D. and S.B. The data was generated by L.H.D, J.K., and S.Y. The data was analyzed by L.H.D, J.K, S.Y, S.B, and S.P.B. supervised the research and experimental design. L.H.D, J.K, S.Y, S.P.B, and S.B. contributed to writing the manuscript. All authors read and approved the content of this manuscript.

## Acknowledgements

We are grateful to Dr. Dong Won Kim (Aarhus University), Dr. Marysia Placzek (University of Sheffield), and Dr. Wendy Yap for providing constructive feedback on the data analysis pipeline and manuscript preparation.

## Figure legends

**Supplementary Figure 1: Construction of a reference hypothalamic RNA-seq atlas with cell type taxonomy. a**, ages sampled by whole hypothalamus scRNA-seq, whole hypothalamus snRNA-seq and scRNA-seq of FACS isolated tanycytes and tanycyte derived cells (TDCs), from P8 to 12 months. **b**, datasets integrated with scVI, grouped by age, and UMAP of the integrated atlas of more than 400,000 cells and nuclei colored by dataset. FACS datasets are GFP^+^ cells from *Rax*-CreERT2; *Sun1* sfGFP (control) and *Rax*-CreERT2; *Nfia/b/x* lox; *Sun1* sfGFP (TKO) mice; P51 to P71 whole hypothalamus data are from the Allen Brain Cell atlas. **c**, **d**, UMAPs of the atlas colored by the 28 classes (**c**) and 149 subclasses (**d**) of the Allen Brain Cell taxonomy. **e**, heatmap of marker gene expression (row z score) across subclasses, grouped by class into glutamatergic neurons, GABAergic neurons, glia, vascular and immune cells.

**Supplementary Figure 2: Taxonomy of *Rax* positive tanycytes and *Rax* derived cells. a**, UMAP of the reference atlas showing scaled *GFP* expression, which marks GFP^+^ tanycytes and TDCs. **b**, percentage of GFP^+^ TDCs that are tanycyte derived neurons (TDNs) or tanycyte derived glia (TDGs) in control and TKO mice. **c**, **d**, class (**c**) and subclass (**d**) composition of GFP^+^ TDCs in control and TKO mice. **e**, **f**, MetaNeighbor similarity (AUROC) between GFP^+^ TDC classes (**e**) or subclasses (**f**) and hypothalamic classes or subclasses of the Allen Brain Cell atlas, with hierarchical clustering of rows and columns.

**Supplementary Figure 3: Xenium panel marker expression in tanycytes and tanycyte-derived cells of the reference atlas. a**, heatmap of Xenium panel genes (row z score) in GFP^+^ tanycytes and TDCs of the scRNA-seq reference atlas, grouped by class and subclass (color bars) into glutamatergic neurons, GABAergic neurons and glia.

**Supplementary Figure 4: Spatiotemporal mapping of major hypothalamic neuronal cell types. a**, **b**, percentage of neurons in the control Xenium atlas by neurotransmitter type (**a**) and hypothalamic neuronal class (**b**) at P16, P45, P90, P180 and P347. **c**, UMAP of Xenium neurons colored by class. **d**, expression of *Gad1* and *Slc17a6* on the UMAP. **e**, UMAP colored by subclass, with representative subclasses labeled. **f**, **g**, subclass composition of GABAergic (**f**) and glutamatergic (**g**) neurons at each age. **h**, spatial maps of neuronal classes and subclasses at tuberal and premammillary levels at P16 and P347, with the corresponding Allen Mouse Brain Reference Atlas sections; dashed lines outline nuclei. **i**, MetaNeighbor similarity (AUROC) between GABAergic (left) and glutamatergic (right) neuronal subclasses of the Xenium atlas and the RNA-seq reference atlas.

**Supplementary Figure 5: Integration of spatial neuronal transcriptomes with neuronal protein markers. a**, **b**, dot plots of marker genes for GABAergic (**a**) and glutamatergic (**b**) neuronal subclasses in the Xenium atlas; color shows z score and dot size the percentage of cells expressing. **c**, hypothalamic subdivisions and nuclei assigned to each GABAergic and glutamatergic subclass. **d**, post Xenium immunostaining for HuC/D and NeuN (magenta) with DAPI, overlaid with Xenium transcripts for *Gad1*, *Gad2*, *Slc17a6*, *Bdnf* and *Fezf1*, in tuberal sections at P16 and P347. Boxed regions of DMH (d1, d4), VMH (d2, d5) and ARH (d3, d6) are enlarged with nucleus specific transcripts (d1′ to d6′). **e**, as in **d**, for premammillary sections with *Gad1*, *Gad2*, *Slc17a6* and *Slc17a7*, and enlarged regions of DMH (e1, e3) and ARH (e2, e4). Scale bars, 250 µm, 100 µm and 50 µm as indicated.

**Supplementary Figure 6: Spatiotemporal mapping and transcriptomics of major hypothalamic glial cell types. a**, UMAP of non-neuronal cells in the control Xenium atlas, colored by class (Astro-Epen, OPC-Oligo, vascular and immune). **b**, class (left) and subclass (right) composition of non-neuronal cells at P16, P45, P90, P180 and P347. **c**, MetaNeighbor similarity (AUROC) between glial subclasses of the Xenium atlas and the RNA-seq reference atlas. **d**, dot plot of marker genes for tanycytes, ependymal cells, astroependymal cells, Astro-NT, Astro-TE, OPCs and oligodendrocytes; color shows z score and dot size the percentage of cells expressing. **e**, UMAP of non-neuronal cells in the Xenium atlas colored by subclass, and expression of *Rax*, *Plekha2*, *Opalin*, *Pdgfra*, *Acsbg1*, *Adgrl4*, *Fmod* and *Ikzf1*. **f**, proportions of tanycytes and ependymal cells (left), Astro-NT, Astro-TE and astroependymal cells (middle) and OPCs and oligodendrocytes (right) at each age, as a percentage of each group. **g**, the same proportions within each group in each section from rostral to caudal at each age; lines are smoothed fits across sections.

**Supplementary Figure 7: Integration of spatial transcriptomics with lineage tracing of *Rax* positive tanycytes. a**, Xenium maps of glial subclasses lining the third ventricle (3V) in control mice at P16, P45, P90, P180 and P347: tanycytes, ependymal cells, Astro-NT, Astro-TE, astroependymal cells and oligodendrocytes. Sections are shown in the rostral to caudal orientation indicated, and dashed boxes mark a dorsal and a ventral region along the 3V at each age. **b**, enlarged views of the boxed regions in **a**, with columns ordered by age and the dorsal (b1, b3, b5, b7, b9) and ventral (b2, b4, b6, b8, b10) regions in the top and bottom rows. **c**, schematic of the alignment of Xenium cell segmentation and transcripts with post Xenium immunostaining of the same section. **d**, **e**, GFP protein immunostaining with DAPI aligned with Xenium transcripts for *GFP*, *Col23a1*, *Frzb* and *Lhx2* in tuberal (**d**) and premammillary (**e**) sections at P45 and P90; GFP^+^ (green) and GFP− (gray) ventricular cells are shown at left. **f**, P347 sections from rostral to caudal immunostained for vimentin (yellow) with DAPI and ribosomal RNA, overlaid with *GFP* (magenta) and *Rax* (gray) transcripts. Scale bars, 250 µm (**a**, **f**) and 50 µm (**b**, **d**, **e**).

**Supplementary Figure 8: Subclass identity, spatial distribution and cross platform validation of tanycyte-derived cells. a** to **c**, MetaNeighbor similarity (AUROC) of Xenium GFP^+^ TDC classes with Xenium endogenous cells (**a**), RNA-seq GFP^+^ TDCs (**b**) and RNA-seq endogenous cells (**c**). **d**, proportion of GFP^+^ TDCs in each shared subclass in the RNA-seq atlas and the Xenium atlas (log scales); the dashed line marks equal proportions. **e**, percentage of GFP^+^ TDCs that are TDNs or TDGs in control mice at P16, P45, P90, P180 and P347. **f**, subclass composition of GFP^+^ glial cells at each age. **g**, subclass composition of TDNs at each age; Other/Misplaced TDNs are TDNs assigned by label transfer to subclasses not typical of the hypothalamus. **h**, TDC subclasses detected in the RNA-seq atlas only (black), the Xenium atlas only (magenta) or both (gray), with the percentage and number of GFP^+^ cells in each subclass. **i**, number of TDCs of each subclass in anterior, middle and posterior bins of the sampled hypothalamus at each age.

**Supplementary Figure 9: Neuropeptide and synaptic gene expression across all tanycyte derived neuron subclasses compared with subclass matched endogenous neurons. a**, neuropeptide, neurotransmitter synthesis and transport, and receptor genes in control endogenous neurons and TDNs, all TDN subclasses pooled with endogenous neurons of the same subclasses. **b**, as in **a** for active zone and release, presynaptic, postsynaptic, ion channel, calcium and metal binding, and plasticity and signaling genes. Color shows z scored mean expression on separate scales for endogenous neurons (gray) and TDNs (green); dot size shows the percentage of cells expressing.

**Supplementary Figure 10: Subclass resolved comparison of synaptic and ion channel gene expression reveals gene selective differences between tanycyte derived and endogenous neurons. a**, active zone and release, presynaptic, postsynaptic, neurotransmitter synthesis and transport, ion channel, receptor, and plasticity and signaling genes in TDNs and endogenous neurons of the ARH-PVp Tbx3 GABA, PVHd-SBPV Six3 Prox1 GABA, TU-ARH Otp Six6 GABA, DMH-LHA Gsx1 GABA, DMH Hmx2 GABA, TMd-DMH Foxd2 GABA, ARH-PVp Tbx3 Glut, VMH Nr5a1 Glut and DMH Nkx2-4 Glut subclasses in control mice; color shows z scored mean expression and dot size the percentage of cells expressing.

**Supplementary Figure 11: Transcriptional comparison of tanycyte-derived and endogenous neurons reveals shared neuronal identity programs. a**, number of genes enriched in control TDNs (green) and endogenous neurons (gray) relative to GFP^+^ tanycyte derived glia (TDGs), split into genes not shared with TDGs (above the line) and shared with TDGs (below the line). **b**, number of genes higher (up) or lower (down) in TDNs than in endogenous neurons of the same subclasses. **c**, volcano plot of the comparison in **b**: average log2 fold change (TDNs / endogenous neurons) against −log10 adjusted *P*; genes are colored by category (yellow, progenitor transcription factors; teal, synaptic genes; purple, neuropeptides; orange, other genes higher in TDNs; slate, other genes higher in endogenous neurons; light gray, not significant), genes in the first three categories and significant genes higher in endogenous neurons are labeled, and the dashed line marks adjusted *P* = 0.05. **d**, Gene Ontology biological process terms enriched in both the TDN and the endogenous neuron markers from **a**, showing −log10 adjusted *P* in TDNs (left) and endogenous neurons (right); dashed lines mark adjusted *P* = 0.05. **e**, gene concept networks of the main shared terms in TDNs (left) and endogenous neurons (right); term node size shows the number of genes and gene node color the log2 fold change. Differential expression used the Seurat Wilcoxon rank sum test on genes detected in at least 20% of cells of either group (log2 fold change > 0.25, Benjamini–Hochberg adjusted *P* < 0.05), on Xenium counts for **a** and on SCTransform v2 values for **b** and **c**; enrichment in **d** and **e** used enrichGO with the whole mouse genome as background and Benjamini–Hochberg correction.

**Supplementary Figure 12: Divergent gene ontology programs of tanycyte-derived and endogenous neurons**. a, Gene Ontology biological process terms enriched among genes higher in control TDNs than in endogenous neurons of the same subclasses, showing −log10 adjusted P in TDNs (left) and endogenous neurons (right); these terms relate to progenitor and developmental programs. b, Gene Ontology biological process and cellular component terms enriched among genes higher in endogenous neurons, shown as in a; these terms relate to synaptic organization and neurotransmission. Dashed lines mark adjusted P = 0.05. Genes were taken from the comparison in **Supplementary Fig. 11b** (Seurat Wilcoxon rank sum test on SCTransform v2 values, log2 fold change > 0.25, Benjamini–Hochberg adjusted P < 0.05) and tested with enrichGO against the whole mouse genome, with Benjamini–Hochberg correction.

**Supplementary Figure 13: TKO tanycyte-derived cells resemble endogenous hypothalamic cell types and keep a similar subclass composition across age. a**, MetaNeighbor similarity (AUROC) between classes of GFP^+^ tanycyte derived cells (TDCs) and endogenous cells in the TKO Xenium atlas. **b**, TDC subclasses detected in the scRNA-seq atlas (control and TKO cells pooled) only (black), the TKO Xenium atlas only (magenta) or both (gray), with the percentage and number of GFP^+^ cells in each. **c**, proportion of GFP^+^ TDCs in each shared subclass in the scRNA-seq atlas and the TKO Xenium atlas (log scales); the dashed line marks equal proportions. **d**, number of TKO TDCs of each subclass in anterior, middle and posterior bins of the sampled hypothalamus at P45, P100 and P180, for TDNs (top) and tanycyte derived glia (TDGs; bottom).

**Supplementary Figure 14: Spatial transcriptomic analysis of monoamine synthesis enzymes, neuropeptides, hormones and receptors in TDNs generated from Nfia/b/x deficient tanycytes. a**, monoamine synthesis, neuropeptide, hormone and receptor genes in TKO TDNs (green) and endogenous neurons (gray) of the ARH-PVp Tbx3 GABA, ARH-PVi Six6 Dopa-GABA and TU-ARH Otp Six6 GABA subclasses; color, z scored mean expression; size, percentage of cells expressing; bars mark HY GABA (orange) and HY Glut (purple) subclasses. **b**, immunostaining for DAPI (gray), GFP (green) and HuC/D and NeuN (magenta) with Xenium transcripts of the boxed regions, showing TDNs of the subclasses in **a** in the arcuate nucleus at P45; green and gray arrowheads mark TDNs and neighboring endogenous neurons. **c**, expression of selected genes in TDNs (green) and endogenous neurons (gray) of the subclasses in **a**; violins show log normalized expression in cells pooled across ages. **d**–**f**, as in **a**–**c** for DMH Hmx2 GABA, DMH Prdm13 GABA, DMH-LHA Gsx1 GABA and TMd-DMH Foxd2 GABA neurons, with DMH Hmx2 GABA TDNs at P45 in **e**. **g**, as in **a** for DMH Nkx2-4 Glut, VMH Nr5a1 Glut, VMH Fezf1 Glut and ARH-PVp Tbx3 Glut neurons. VMH Fezf1 Glut TDNs are rare in TKO mice (**Supplementary Fig. 13d**), so comparisons for this subclass are based on few cells. **h**, as in **b** for DMH Prdm13 GABA and DMH-LHA Gsx1 GABA TDNs at P45 and TMd-DMH Foxd2 GABA TDNs at P180. **i**, as in **c** for the subclasses in **g**. **j**, as in **b** for ARH-PVp Tbx3 Glut TDNs in the tuberal arcuate nucleus at P180. In **c**, **f** and **i**, two sided Wilcoxon rank sum test; ns, not significant; \**P* < 0.05; \*\**P* < 0.01; \*\*\**P* < 0.001; \*\*\*\**P* < 0.0001. Scale bars, 50 µm and 25 µm as indicated.

**Supplementary Figure 15: Spatial transcriptomic analysis of neurotransmitter transporters, ion channels and synaptic protein expression in TDNs generated from Nfia/b/x deficient tanycytes. a**, ion channel, neurotransmitter, calcium binding protein and synaptic protein genes in TKO TDNs (green) and endogenous neurons (gray) of the HY GABA subclasses ARH-PVp Tbx3 GABA, ARH-PVi Six6 Dopa-GABA, TU-ARH Otp Six6 GABA, DMH Hmx2 GABA, DMH Prdm13 GABA, DMH-LHA Gsx1 GABA and TMd-DMH Foxd2 GABA; color, z scored mean expression; size, percentage of cells expressing. **b**, expression of selected genes from **a** in TDNs (green) and endogenous neurons (gray) of each subclass; violins show log normalized expression in cells pooled across ages. **c**, Xenium maps of a P45 TKO section through the ARH and DMH. Left (gray bar), endogenous neurons colored by subclass, with tanycytes and ependymal cells, and *Grik3* and *Cntnap4* expression in the boxed region. Right (green bar), TDNs and tanycytes in the same section, with *Grik3* and *Cntnap4* expression in TDNs in the boxed region. **d**–**f**, as in **a**–**c** for the HY Glut subclasses ARH-PVp Tbx3 Glut, VMH Fezf1 Glut, VMH Nr5a1 Glut and DMH Nkx2-4 Glut, with *Kctd12* and *Grik3* expression in **f**; maps in **f** also show DMH Hmx2 Glut neurons. VMH Fezf1 Glut TDNs are rare in TKO mice (**Supplementary Fig. 13d**), so comparisons for this subclass are based on few cells. In **b** and **e**, two sided Wilcoxon rank sum test; ns, not significant; \**P* < 0.05; \*\**P* < 0.01; \*\*\**P* < 0.001; \*\*\*\**P* < 0.0001. Scale bars, 200 µm.

**Supplementary Figure 16: Tanycyte-derived neurons in control and TKO mice share higher expression of neurodevelopmental genes than endogenous neurons. a**, volcano plot of genes in TKO TDNs compared with subclass matched TKO endogenous neurons: average log2 fold change (TDNs / endogenous neurons) against −log10 adjusted *P*. Genes are colored by category as in **Supplementary Fig. 11** (yellow, progenitor transcription factors; teal, synaptic genes; purple, neuropeptides; orange, other genes higher in TDNs; slate, other genes higher in endogenous neurons; light gray, not significant), and the dashed line marks adjusted *P* = 0.05. *GFP* is not shown. *Nfia*, *Nfib* and *Nfix* transcripts are still detected in TKO TDNs. **b**, Gene Ontology biological process terms enriched among genes higher in TDNs (TDN up) or higher in endogenous neurons (endogenous up) in control and TKO mice. Terms are the ten with the lowest adjusted *P* among genes higher in TKO TDNs; color, −log10 Benjamini–Hochberg adjusted *P*; size, number of genes; black rings mark adjusted *P* < 0.05. Differential expression used the Seurat Wilcoxon rank sum test on SCTransform v2 values for genes detected in at least 20% of cells of either group (log2 fold change > 0.25, Benjamini–Hochberg adjusted *P* < 0.05). Enrichment used enrichGO with the Xenium panel genes as background, terms with 10 to 500 panel genes and Benjamini–Hochberg correction.

**Supplementary Figure 17: Position of tanycyte-derived neurons along the third ventricle and their progenitor gene expression. a**, median position along the third ventricle wall of the TDNs of each subclass against that of endogenous neurons of the same subclass lying within 100 µm of the wall, in control (left) and *Nfia/b/x*-deficient (right) mice; colour, subclass; point size, number of TDNs; dashed line, equality. rho, Spearman rank correlation across subclasses, with *P* from 1,000 shuffles of subclass labels among TDNs within sections. TDN medians lie below the line in both genotypes, that is TDNs are located more ventrally than their endogenous counterparts. **b**, anterior to posterior position (mm from bregma) of control endogenous neurons, control TDNs, *Nfia/b/x*-deficient endogenous neurons and *Nfia/b/x*-deficient TDNs for each of the 11 subclasses shown in Fig. 6; violins, all cells of each group, with the cells drawn on top because every cell of a section shares one A-P value; bars, medians; brackets as in Fig. 6. The numbers of TDNs in anterior, middle and posterior bins are given in **Supplementary Figs 8i and 13d. c**, progenitor, synaptic and immature neuron scores against distance from the third ventricle wall, in endogenous neurons and TDNs of each genotype; line, mean over sections; shading, s.e.m.; ages pooled. **d**, difference between each TDN and its matched endogenous neuron, matched on subclass, section and distance from the wall, at each age, for all matched pairs (top) and for pairs with no tanycyte or ependymal cell among their 15 nearest cells (bottom); points, sections; line, median; *P*, paired Wilcoxon test over sections with Benjamini–Hochberg correction.

**Supplementary Figure 18: Electrophysiological properties of control tanycyte-derived neurons in young and adult mice. a**, DIC images (left) and voltage responses to depolarizing current steps (right) of spiking GFP^+^ TDNs at P17 (top) and P88 (bottom); arrows mark the recorded cells. **b**, as in **a** for non-spiking GFP^+^ non-neuronal tanycyte derived cells (TDCs) at P17 (top) and P91 (bottom). **c**, proportions of spiking (neuron) and non-spiking GFP^+^ TDCs in young (P17 to P18) and adult (P70 to P98) control mice (*P* = 0.0035, two sided Fisher’s exact test). **d**, resting membrane potential (RMP) of TDNs and neighboring endogenous neurons (young, −55.7 ± 2.8 versus −52.3 ± 1.7 mV, *P* = 0.5260; adult, −56.0 ± 2.1 versus −41.2 ± 2.8 mV, *P* = 0.0004). **e**, voltage responses to a −10 pA step, used to calculate input resistance. **f**, input resistance (young, 1011.5 ± 158.7 versus 1079.5 ± 191.5 MΩ, *P* = 0.7689; adult, 1249.4 ± 131.8 versus 612.6 ± 144.0 MΩ, *P* = 0.0022). **g**, voltage responses to 10 to 40 pA current steps in young (top) and adult (bottom) endogenous neurons and TDNs. **h**, current to spike frequency relationships in young (top) and adult (bottom) mice. **i**, spontaneous postsynaptic currents (sPSCs) in each group. **j**, sPSC frequency (young, 4.9 ± 1.9 versus 7.3 ± 3.3 Hz, *P* = 1.0000; adult, 5.0 ± 1.5 versus 1.4 ± 0.4 Hz, *P* = 0.0136). **k**, sPSC amplitude (young, 20.5 ± 1.2 versus 19.1 ± 1.2 pA, *P* = 0.5048; adult, 20.3 ± 1.4 versus 14.4 ± 1.5 pA, *P* = 0.0175). Values are endogenous neurons versus TDNs, mean ± s.e.m.; points are cells. Cells (young endogenous, young TDNs, adult endogenous, adult TDNs): *n* = 15, 22, 16, 8 (**d**, **f**), 15, 22, 15, 8 (**h**), 15, 21, 15, 7 (**j**) and 15, 20, 15, 6 (**k**). Comparisons used two sided Mann–Whitney *U* tests, in **h** at each current step as in Fig. 7. ns, not significant; \**P* < 0.05; \*\**P* < 0.01; \*\*\**P* < 0.001. These recordings are the control cells of Fig. 7.

**Supplementary Table 1:** Features used for reference atlas integration and imputation onto the Xenium spatial atlas. “Genes” column lists the 5,034 genes imputed onto the hypothalamic Xenium spatial atlas. The list was generated by finding 5,000 variable features within the reference hypothalamic RNA-seq atlas and adding Xenium panel genes missing from that set.

**Supplementary Table 2:** Mouse hypothalamic and brain panel used in the 10x Xenium platform. The mouse hypothalamic and brain Xenium gene panel imaged in this study. “Genes” column is the gene name for each gene. “Ensembl_ID” column is the corresponding Ensembl identifier for each gene. “Annotation” column gives the general cell types that express each marker and/or the gene’s function.

**Supplementary Table 3:** Xenium gene panel expression in classes from the reference hypothalamic RNA-seq atlas. Marker gene lists for classes from the reference hypothalamic RNA-seq atlas. “Genes” column is the gene name for each gene and contains differentially expressed genes between all pairs of classes from the reference hypothalamic RNA-seq atlas. “avg_log2FC” column is the average log2 fold change for each gene. “p_val” column is the p value and “p_val_adj” column is the adjusted p value for each gene. “pct.1” column is the percentage of cells in the class that express the gene, and “pct.2” column is the percentage of cells in other classes that express the gene. Tables 4 to 20 use the same columns.

**Supplementary Table 4:** Xenium gene panel expression in subclasses from the reference hypothalamic RNA-seq atlas. Marker gene lists for subclasses from the reference hypothalamic RNA-seq atlas.

**Supplementary Table 5:** Xenium gene panel expression in tanycyte-derived classes from the reference hypothalamic RNA-seq atlas. Marker gene lists for tanycyte-derived classes from the reference hypothalamic RNA-seq atlas.

**Supplementary Table 6:** Xenium gene panel expression in tanycyte-derived subclasses from the reference hypothalamic RNA-seq atlas. Marker gene lists for tanycyte-derived subclasses from the reference hypothalamic RNA-seq atlas.

**Supplementary Table 7:** Xenium gene panel expression in neuronal classes from the Xenium hypothalamic spatial atlas. Marker gene lists for neuronal classes from the Xenium hypothalamic spatial atlas.

**Supplementary Table 8:** Xenium gene panel expression in neuronal subclasses from the Xenium hypothalamic spatial atlas. Marker gene lists for neuronal subclasses from the Xenium hypothalamic spatial atlas.

**Supplementary Table 9:** Xenium gene panel expression in non-neuronal classes from the Xenium hypothalamic spatial atlas. Marker gene lists for non-neuronal classes from the Xenium hypothalamic spatial atlas.

**Supplementary Table 10:** Xenium gene panel expression in non-neuronal subclasses from the Xenium hypothalamic spatial atlas. Marker gene lists for non-neuronal subclasses from the Xenium hypothalamic spatial atlas.

**Supplementary Table 11:** Xenium gene panel expression in wildtype GFP-positive tanycytes and tanycyte-derived cells at class level from the Xenium hypothalamic spatial atlas. Marker gene lists for GFP-positive neuronal and non-neuronal classes from the Xenium hypothalamic spatial atlas.

**Supplementary Table 12:** Xenium gene panel expression in wildtype GFP-positive tanycytes and tanycyte-derived cells at subclass level from the Xenium hypothalamic spatial atlas. Marker gene lists for GFP-positive neuronal and non-neuronal subclasses from the Xenium hypothalamic spatial atlas.

**Supplementary Table 13:** Xenium gene panel expression in wildtype GFP-positive tanycyte-derived neurons and endogenous neurons at class level from the Xenium hypothalamic spatial atlas. Marker gene lists for GFP-positive tanycyte-derived and endogenous neuronal classes from the Xenium hypothalamic spatial atlas.

**Supplementary Table 14:** Xenium gene panel expression in wildtype GFP-positive tanycyte-derived neurons and endogenous neurons at subclass level from the Xenium hypothalamic spatial atlas. Marker gene lists for GFP-positive tanycyte-derived and endogenous neuronal subclasses from the Xenium hypothalamic spatial atlas.

**Supplementary Table 15:** Xenium gene panel expression in Nfia/b/x-deficient GFP-positive tanycytes and tanycyte-derived cells at class level from the Xenium hypothalamic spatial atlas. Marker gene lists for GFP-positive neuronal and non-neuronal classes from the Xenium hypothalamic spatial atlas.

**Supplementary Table 16:** Xenium gene panel expression in Nfia/b/x-deficient GFP-positive tanycytes and tanycyte-derived cells at subclass level from the Xenium hypothalamic spatial atlas. Marker gene lists for GFP-positive neuronal and non-neuronal subclasses from the Xenium hypothalamic spatial atlas.

**Supplementary Table 17:** Position of tanycyte-derived neuron subclasses across age in *Nfia/b/x*-deficient mice. Sheets give the Spearman rank correlation of the subclass median positions between each pair of ages (Between ages), the test of whether each subclass changed position with age (Per subclass), and the subclass medians the correlations are computed from (Subclass medians). Position is measured along the third ventricle wall, from 0 ventral to 1 dorsal, as lateral distance from the third ventricle and as anterior-posterior level relative to bregma. Change with age is tested with a linear mixed model with section as a random effect and a likelihood ratio test, with Benjamini-Hochberg correction across subclasses and measures. Subclasses with at least 10 TDNs at every age are included; 18 qualify. Only *Nfia/b/x*-deficient mice are shown, because controls yield 53 to 70 TDNs per age and only three control subclasses reach even 5 TDNs at every age. Note: each genotype and age is represented by one animal and the animals contributed different sections, so the anterior-posterior values are given for completeness only and no anterior-posterior claim is made in the text.

**Supplementary Table 18:** Xenium gene panel expression in Nfia/b/x-deficient GFP-positive tanycyte-derived neurons and endogenous neurons at class level from the Xenium hypothalamic spatial atlas. Marker gene lists for GFP-positive tanycyte-derived and endogenous neuronal classes from the Xenium hypothalamic spatial atlas.

**Supplementary Table 19:** Xenium gene panel expression in Nfia/b/x-deficient GFP-positive tanycyte-derived neurons and endogenous neurons at subclass level from the Xenium hypothalamic spatial atlas. Marker gene lists for GFP-positive tanycyte-derived and endogenous neuronal subclasses from the Xenium hypothalamic spatial atlas.

**Supplementary Table 20:** Xenium gene panel expression in wildtype and Nfia/b/x-deficient GFP-positive tanycytes and tanycyte-derived cells at class level from the Xenium hypothalamic spatial atlas. Marker gene lists for wildtype and Nfia/b/x-deficient GFP-positive neuronal and non-neuronal classes from the Xenium hypothalamic spatial atlas.

**Supplementary Table 21:** Xenium gene panel expression in wildtype and Nfia/b/x-deficient GFP-positive tanycytes and tanycyte-derived cells at subclass level from the Xenium hypothalamic spatial atlas. Marker gene lists for wildtype and Nfia/b/x-deficient GFP-positive neuronal and non-neuronal subclasses from the Xenium hypothalamic spatial atlas.

**Supplementary Table 22:** Summary of marker genes for wildtype and *Nfia/b/x*-deficient GFP-positive tanycyte-derived neurons and their endogenous counterparts. Tentative cell-type annotations at the class and subclass level are provided along with top marker genes for each population. Populations are split by the confidence of the subclass assignment, given as the MapMyCells bootstrapping probability, and TDNs assigned to subclasses not typical of the hypothalamus are reported as Other/Misplaced. Sheets give one row per genotype, population, confidence group and subclass (Summary), the full marker gene lists, and the subclass assignment and bootstrapping probability of every TDN (TDN cells). Markers were identified within each genotype and confidence group by Wilcoxon rank sum test on log-normalized Xenium counts, keeping genes with a minimum log2 fold change of 0.25, expression in at least 20% of cells and Benjamini-Hochberg adjusted *P* < 0.05. Note: these marker genes are only validated at the transcript level and will need to be validated at the protein level.

