## Supplementary figures and images for "Neuronal subtype specification and functional maturation diverge during postnatal hypothalamic neurogenesis"

### Supplemental Figure 1

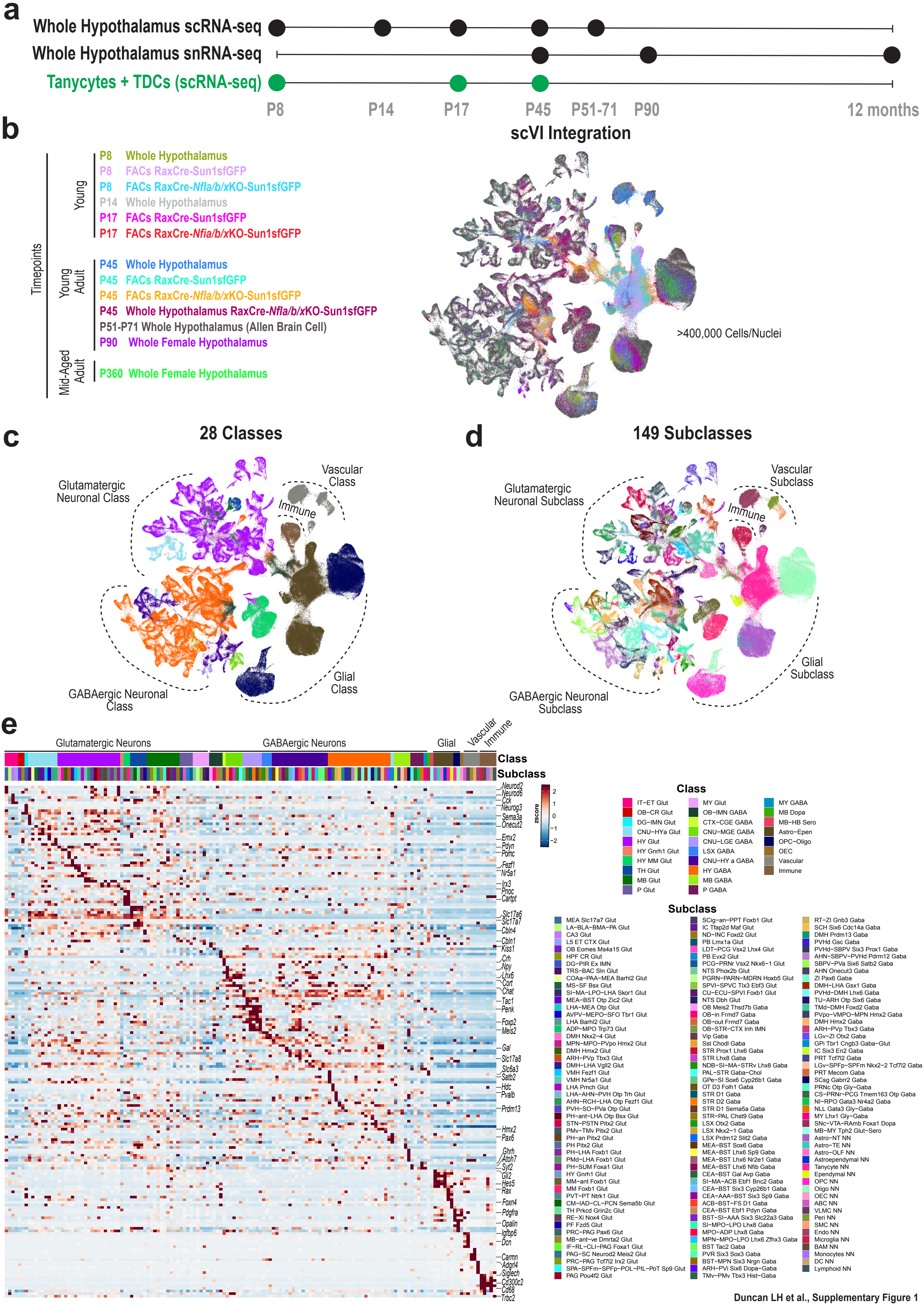


**Duncan LH et al., Supplementary Figure 1**

### Supplemental Figure 2

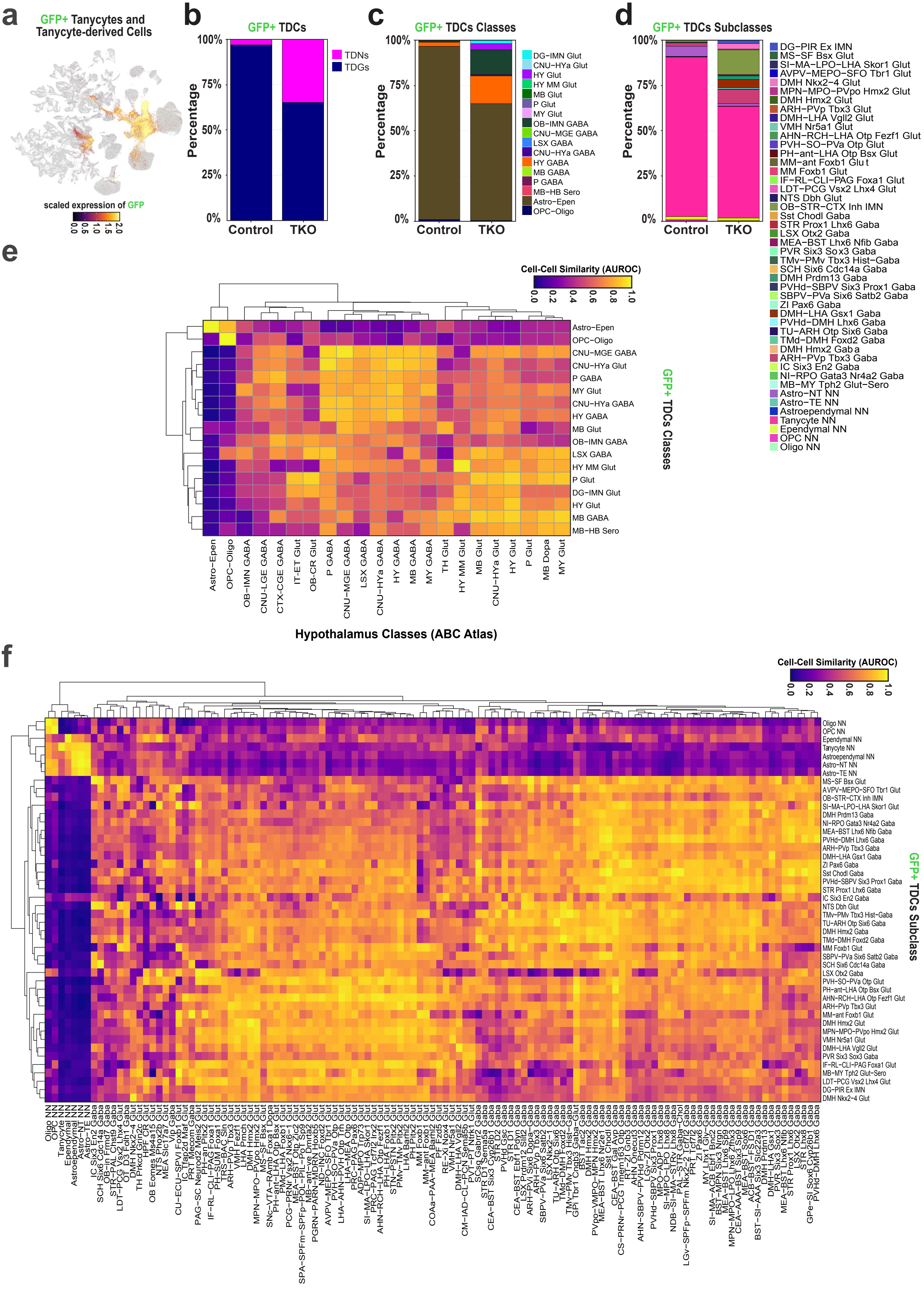


Duncan LH et al., Supplementary Figure 2

### Supplemental Figure 3

**a**

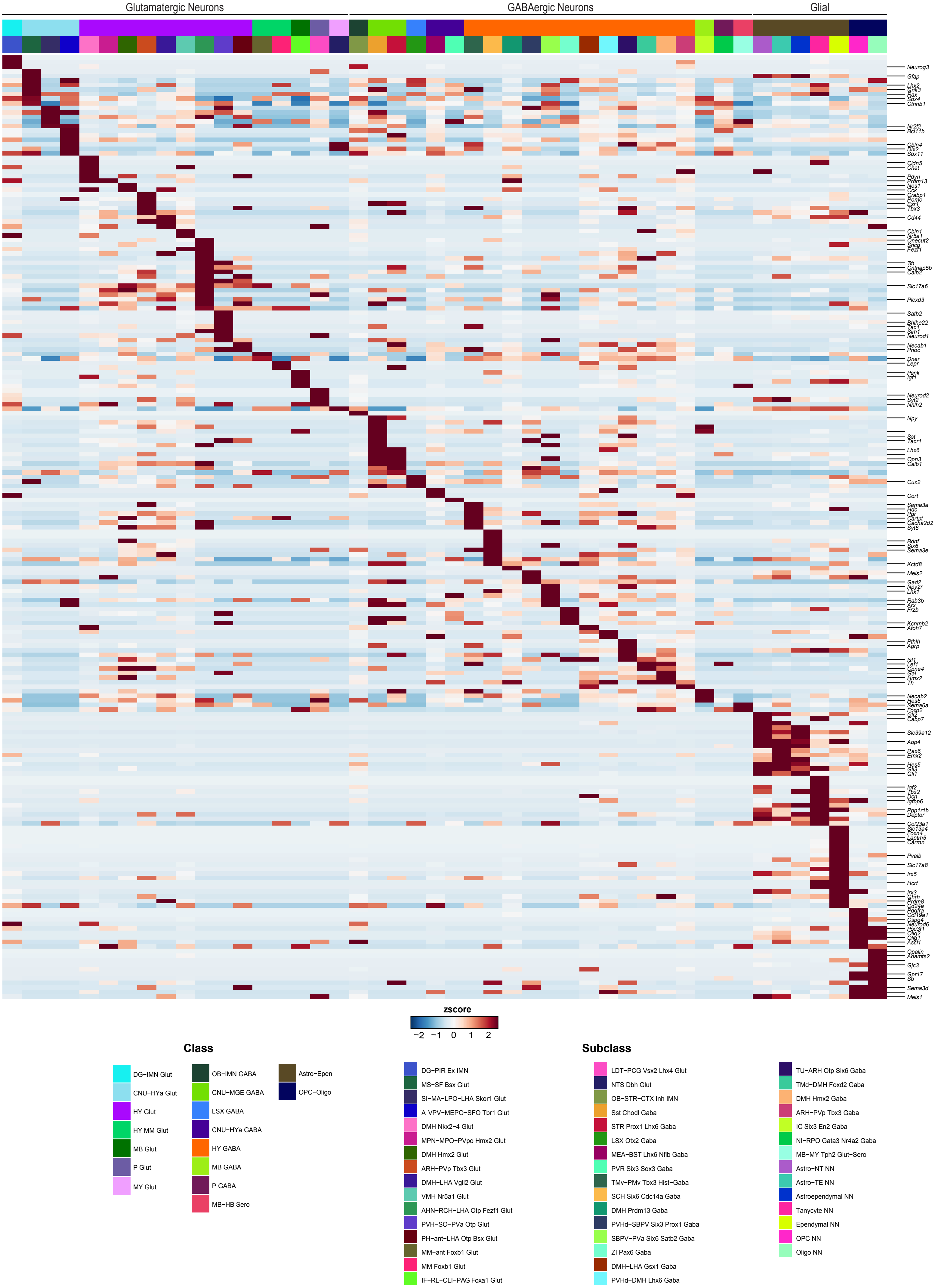


**Duncan LH et al., Supplementary Figure 3**

### Supplemental Figure 4

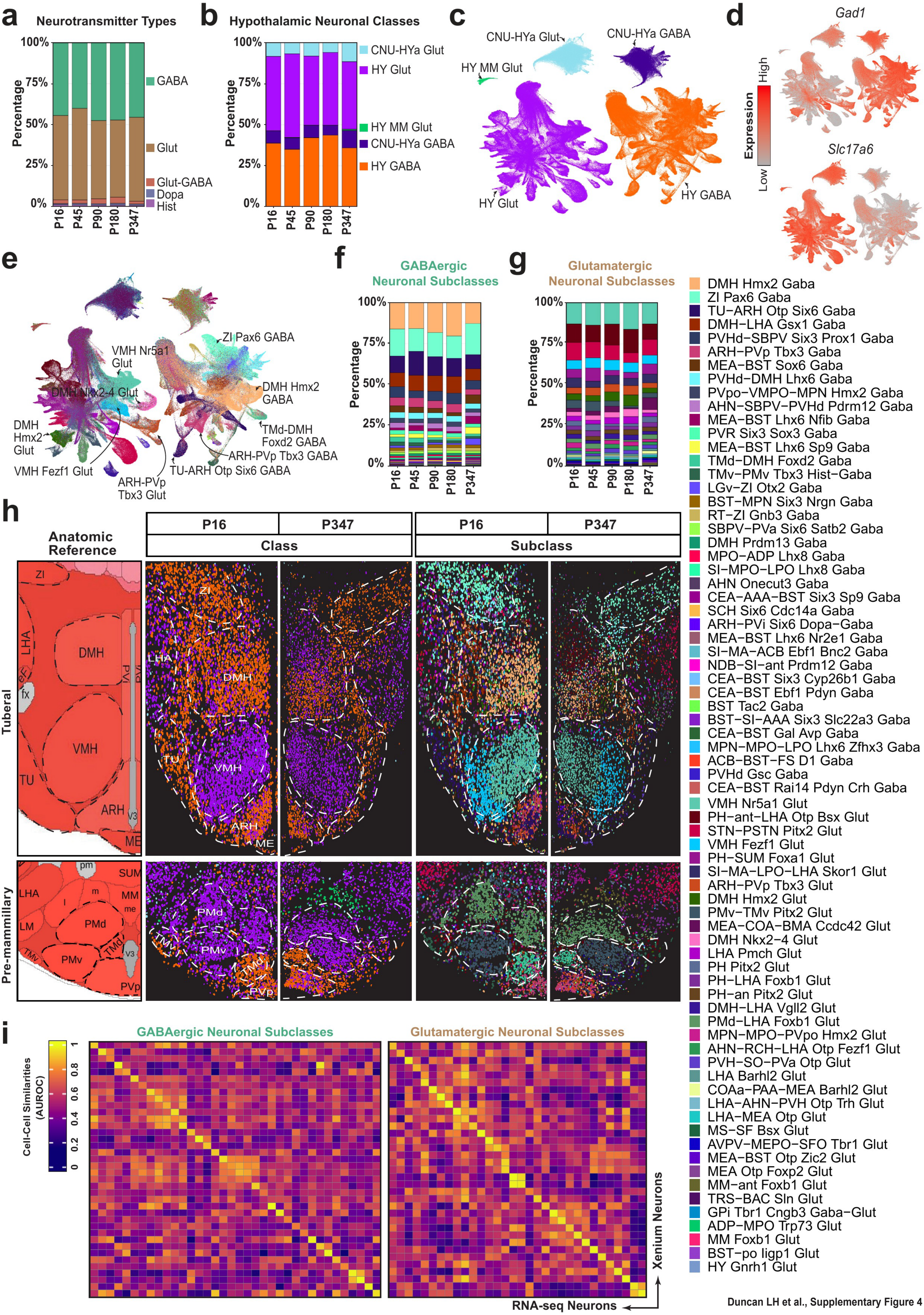


Duncan LH et al., Supplementary Figure 4

### Supplemental Figure 6

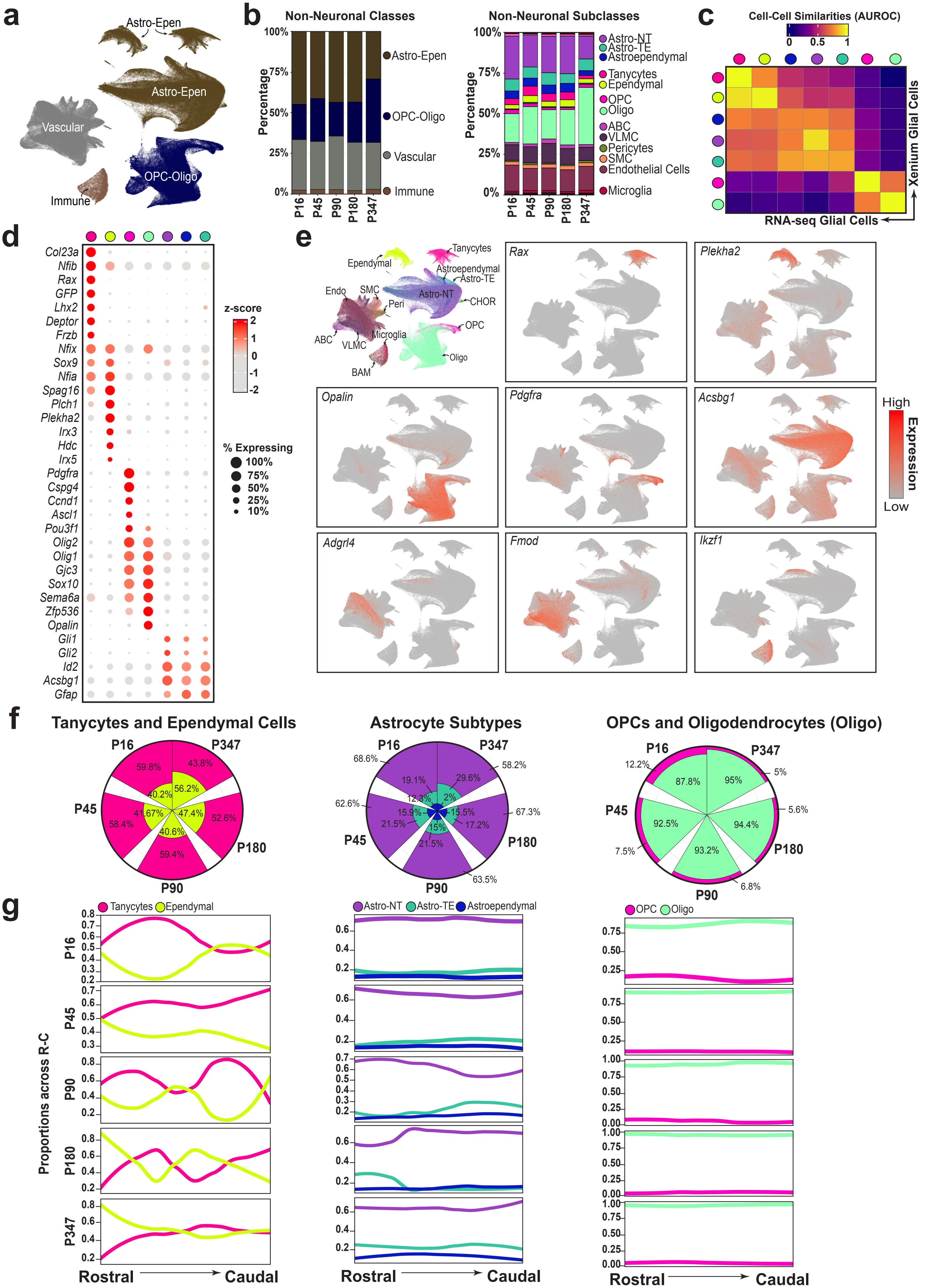


**Duncan LH et al., Supplementary Figure 6**

### Supplemental Figure 7

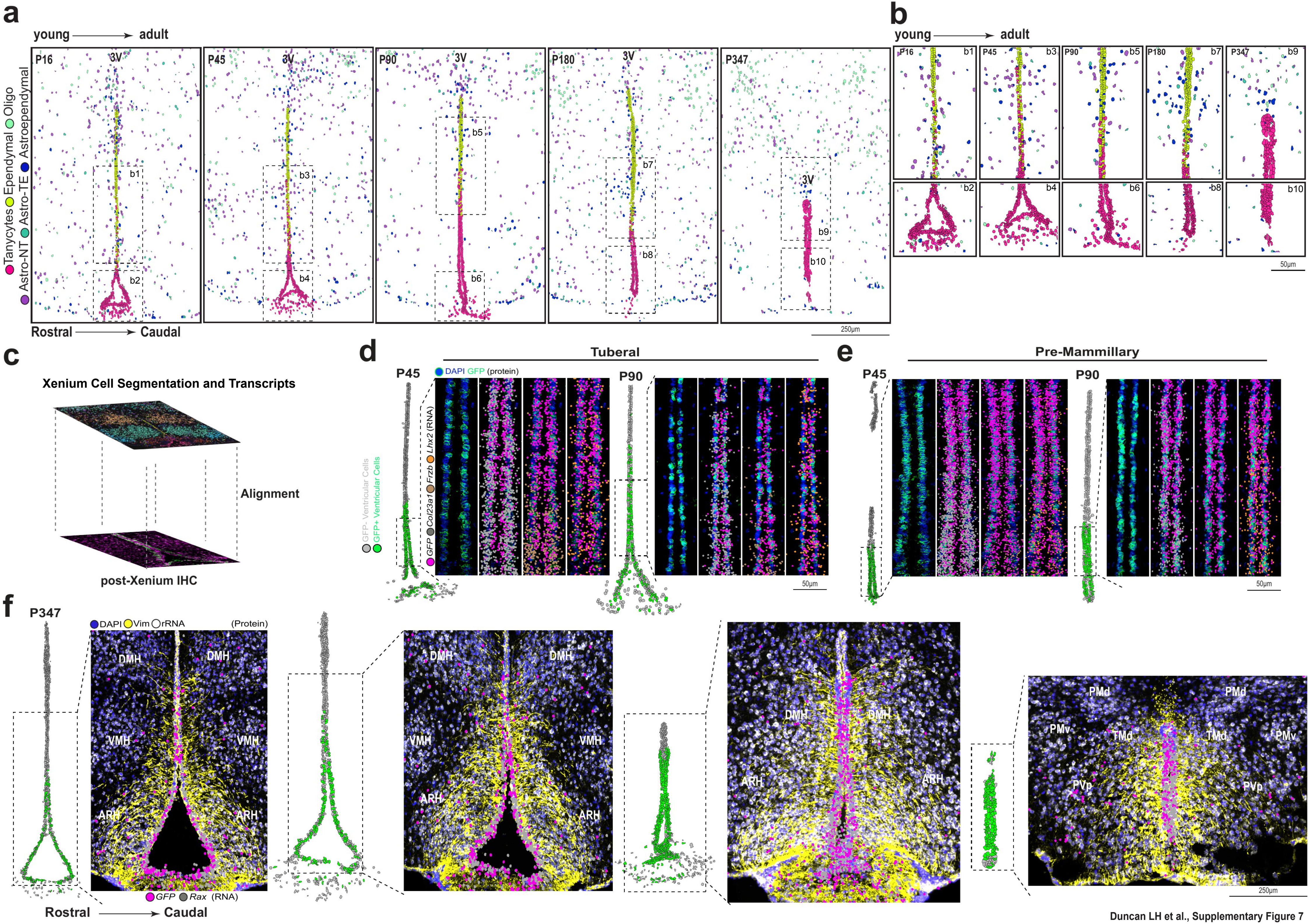


Duncan LH et al., Supplementary Figure 7

### Supplemental Figure 8

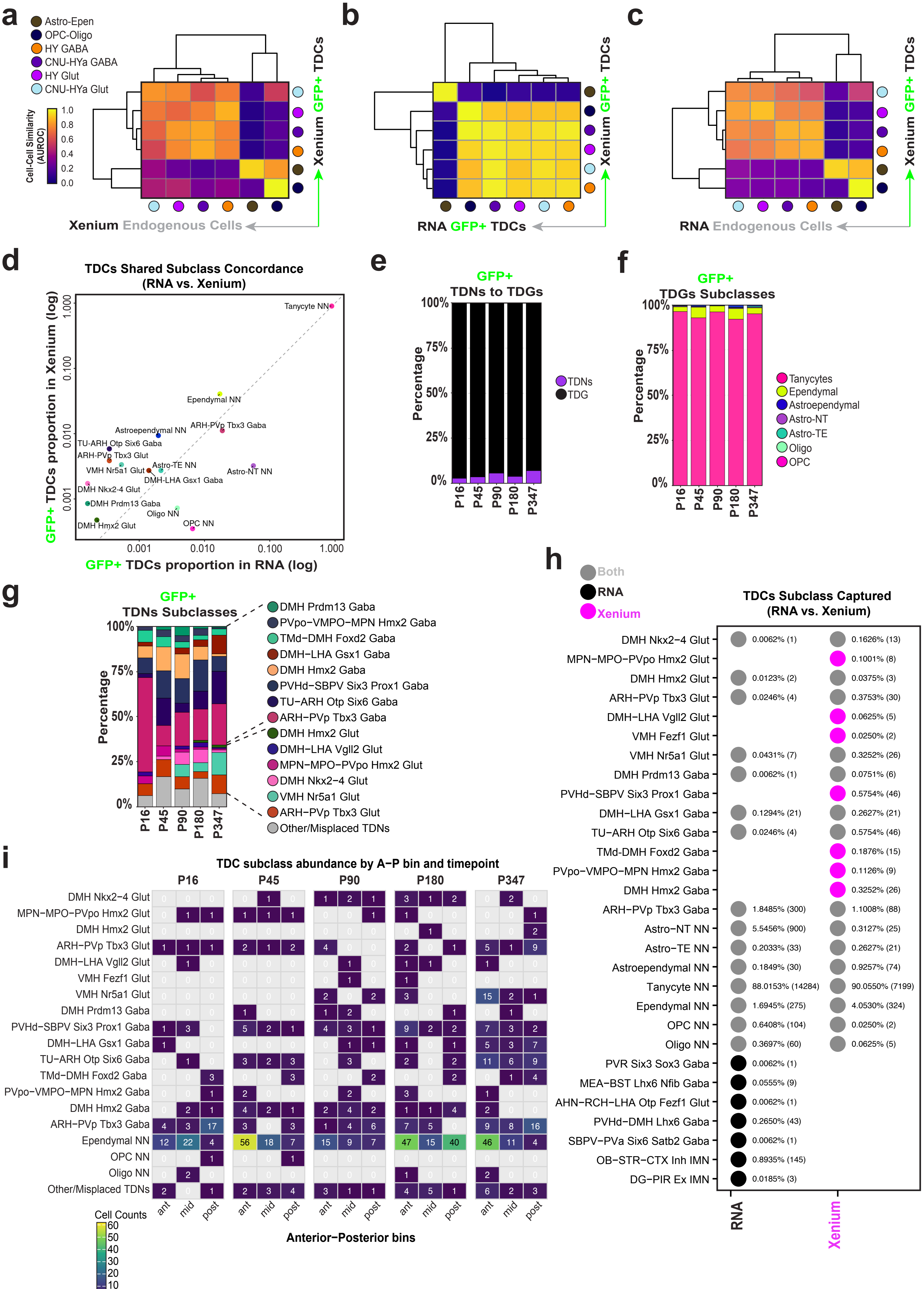


Duncan LH et al., Supplementary Figure 8

### Supplemental Figure 9

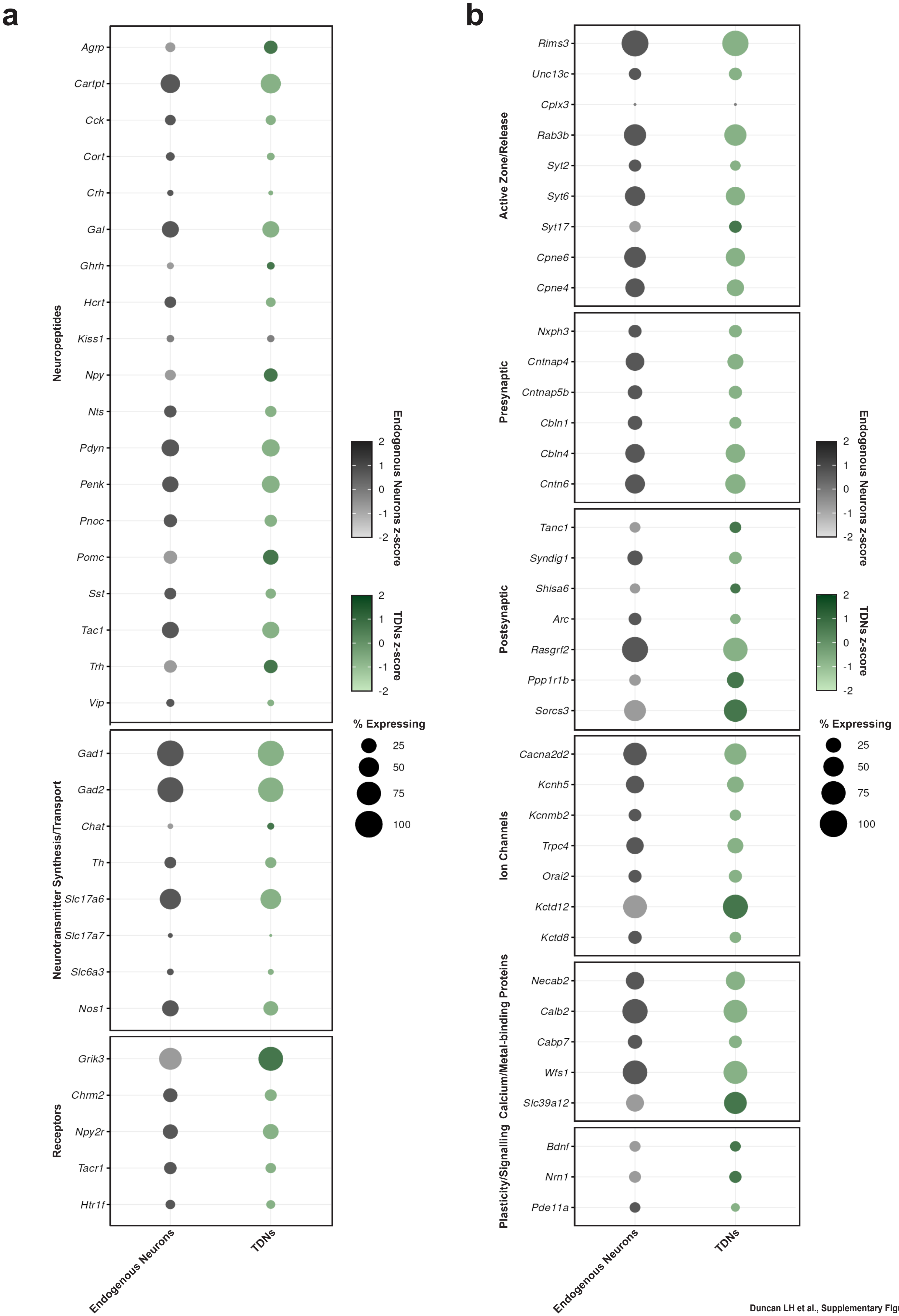


Duncan LH et al., Supplementary Figure 9

### Supplemental Figure 10

# a

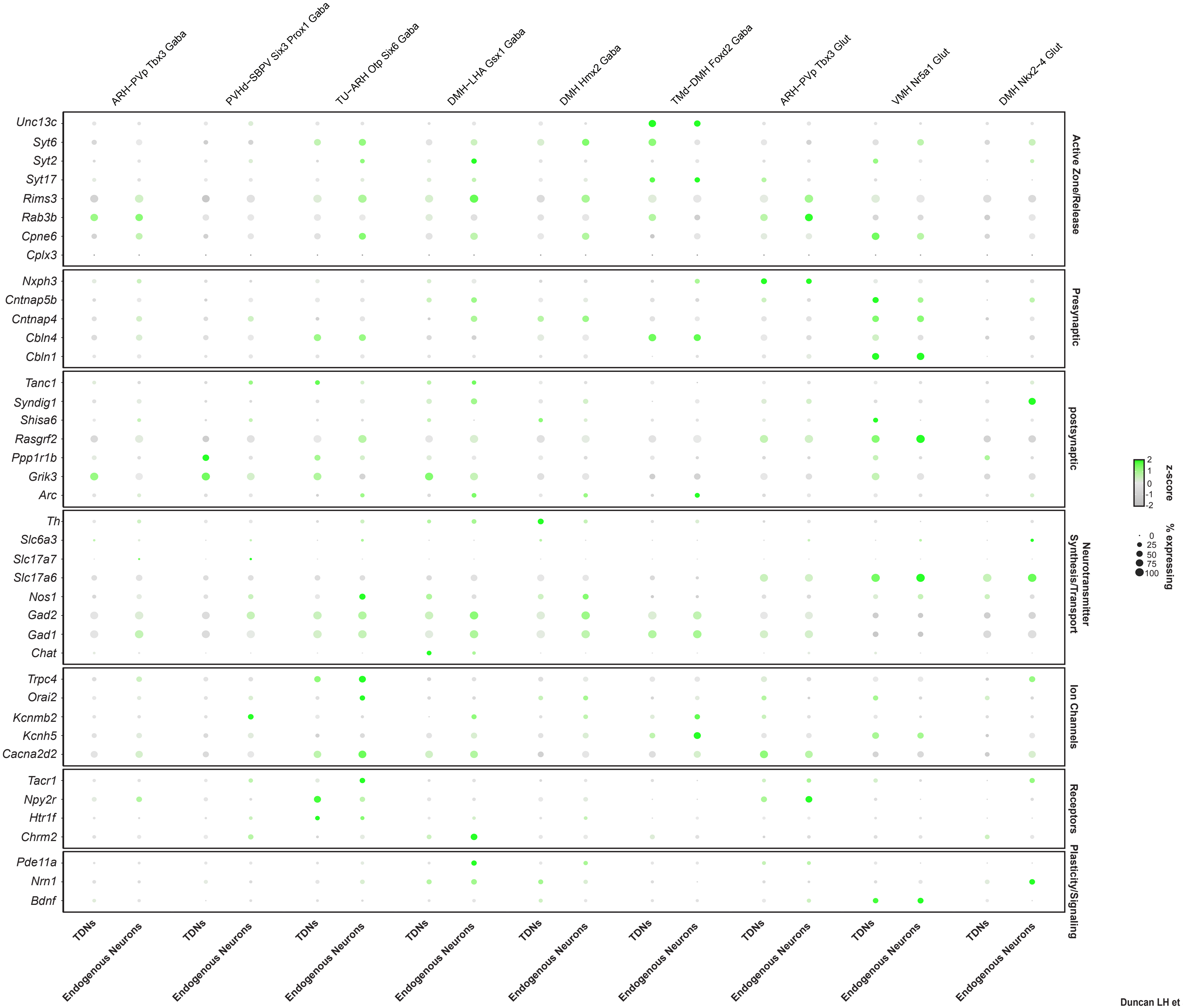


Duncan LH et al., Supplementary Figure 10

### Supplemental Figure 11

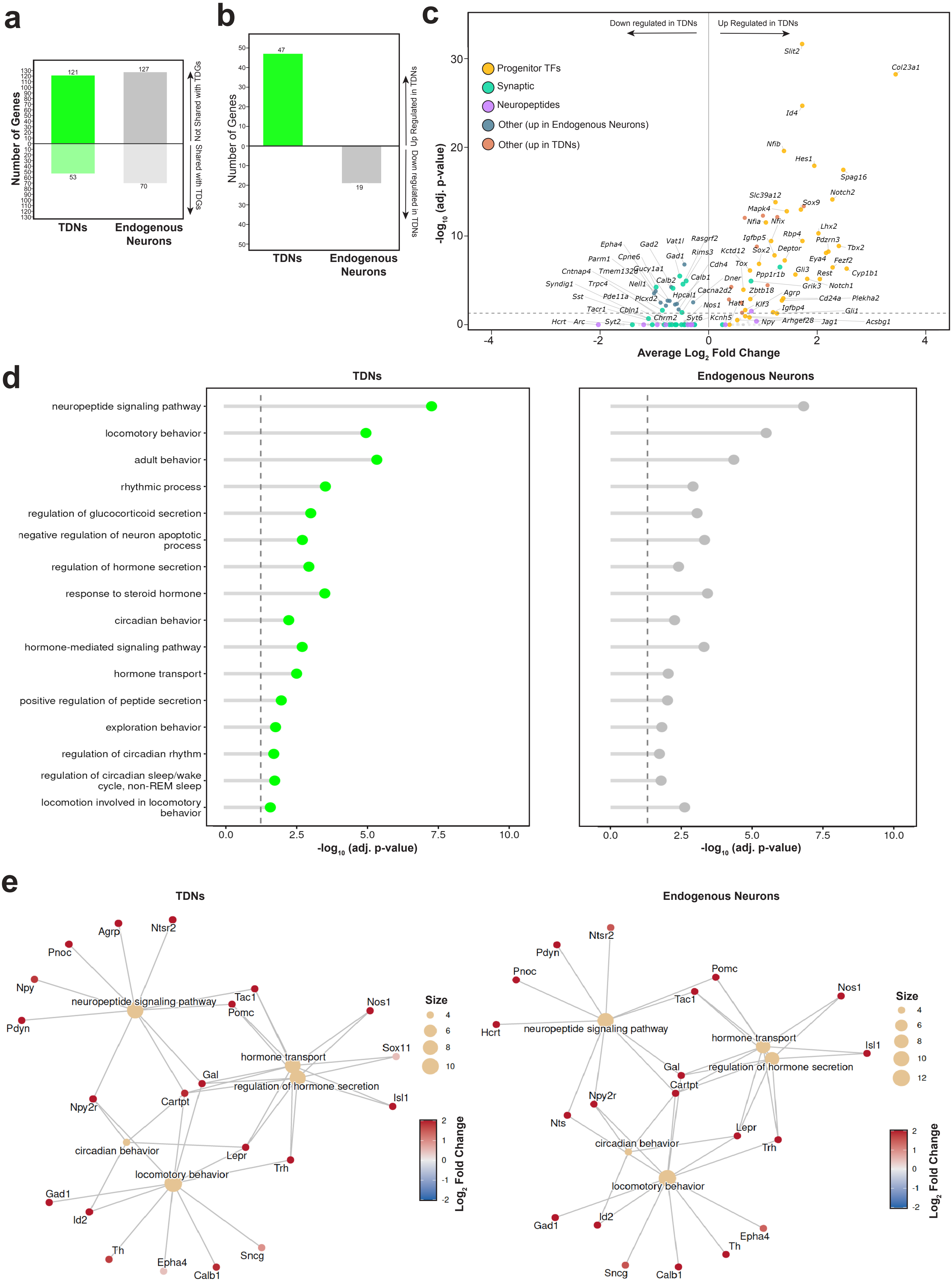


**Duncan LH et al., Supplementary Figure 11**

### Supplemental Figure 12

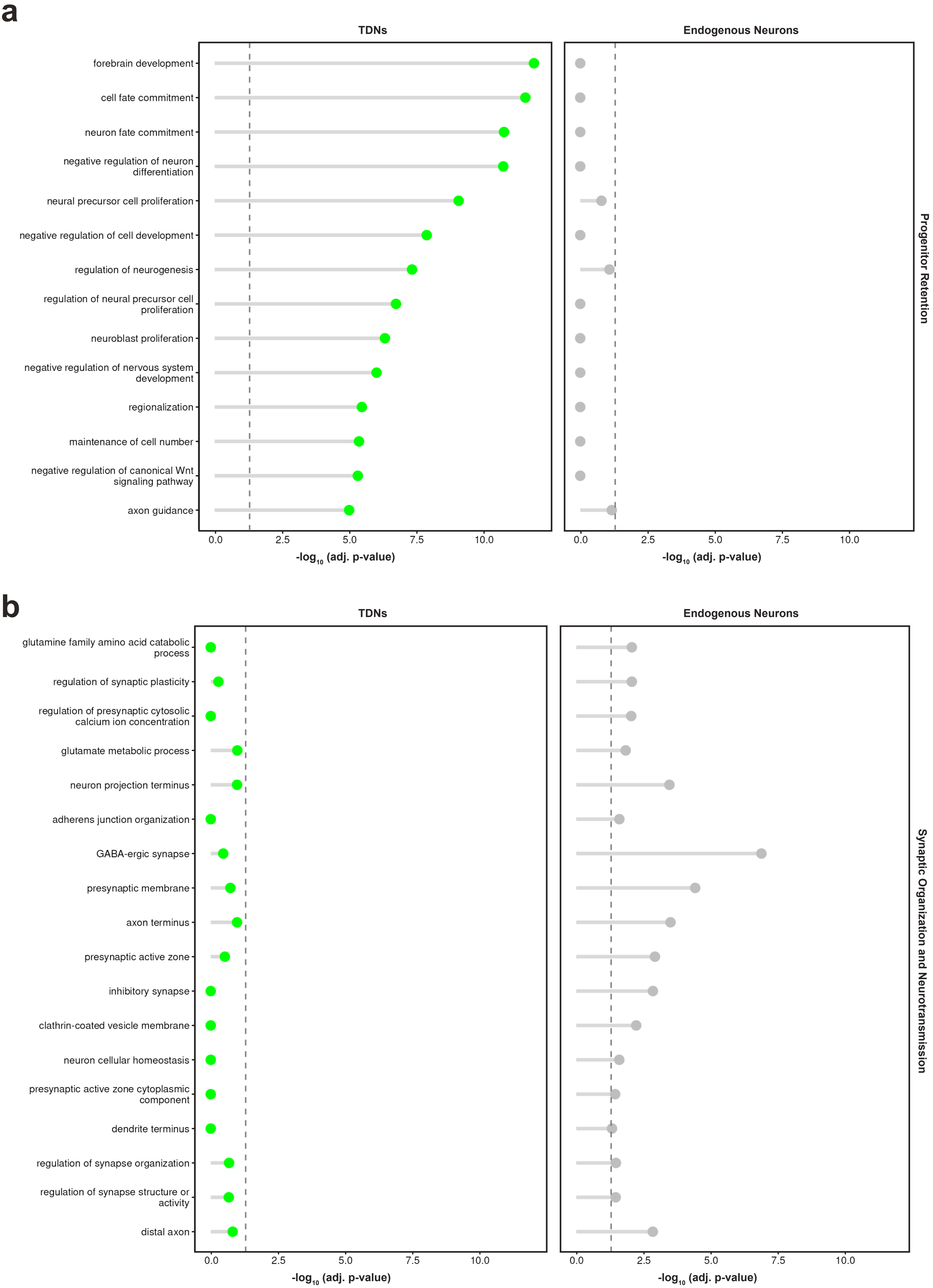


**Duncan LH et al., Supplementary Figure 12**

### Supplemental Figure 13

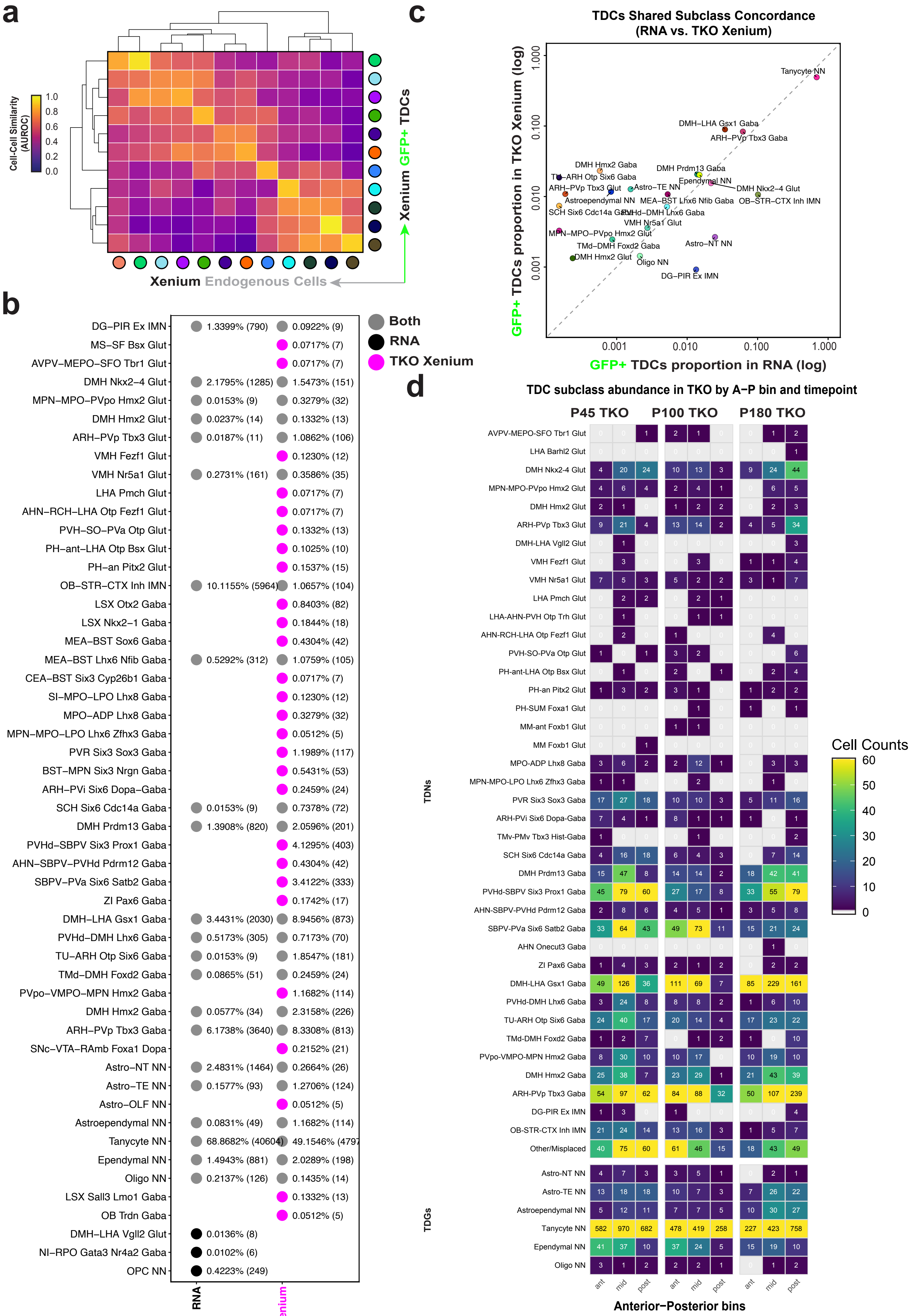



Duncan LH et al., Supplementary Figure 13

### Supplemental Figure 14

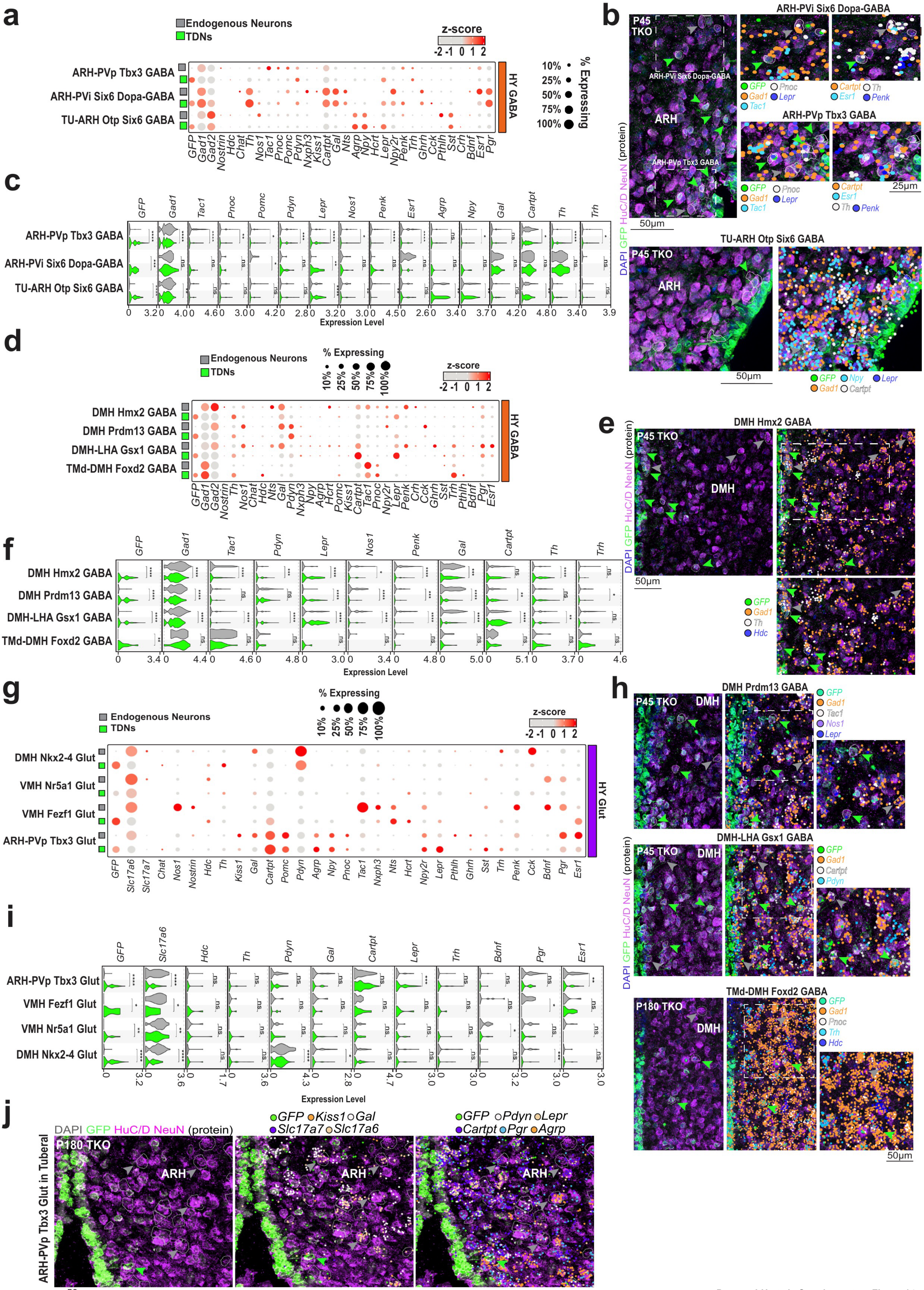


Duncan LH et al., Supplementary Figure 14

### Supplemental Figure 15

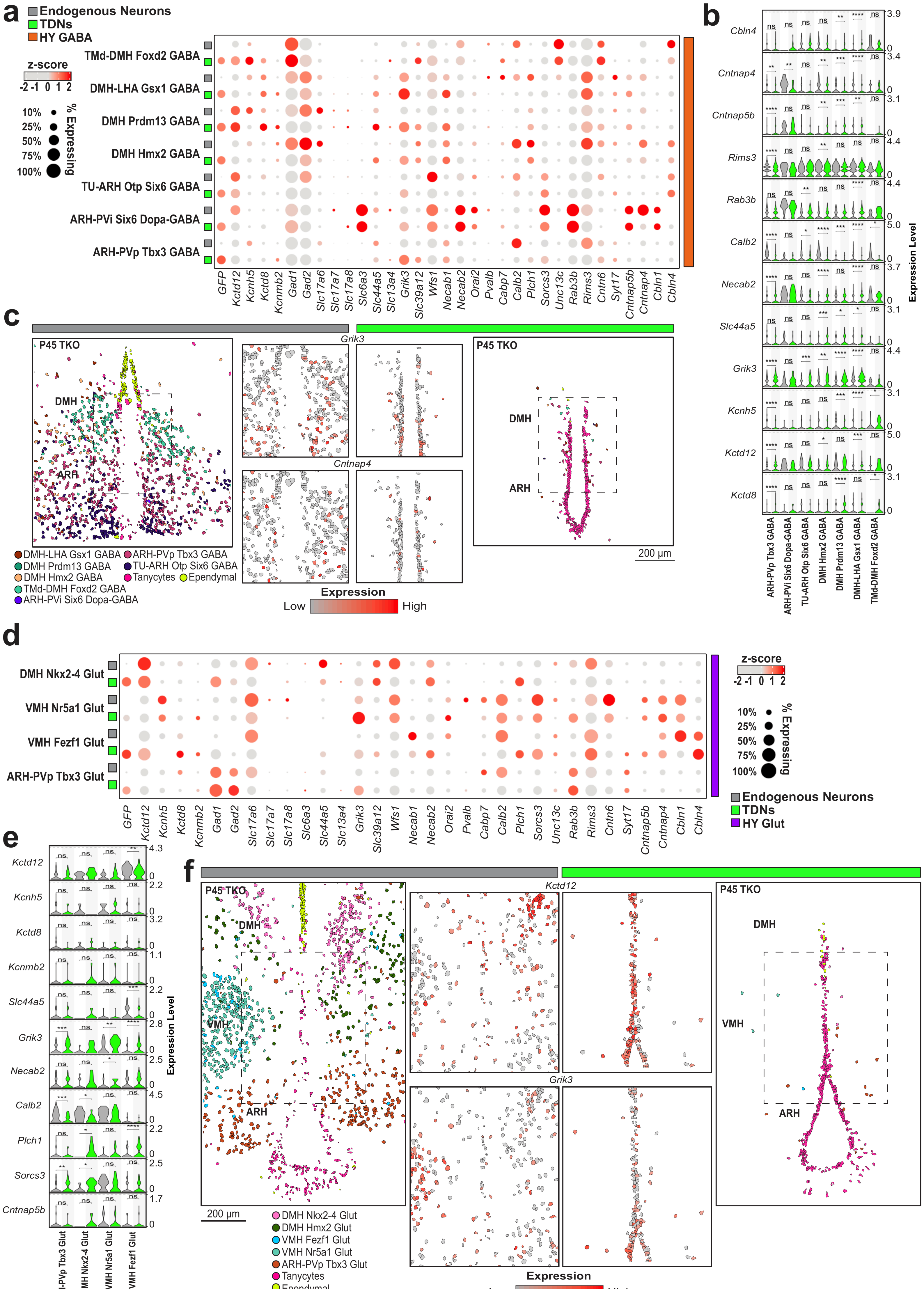


Duncan LH et al., Supplementary Figure 15

### Supplemental Figure 16

**a**

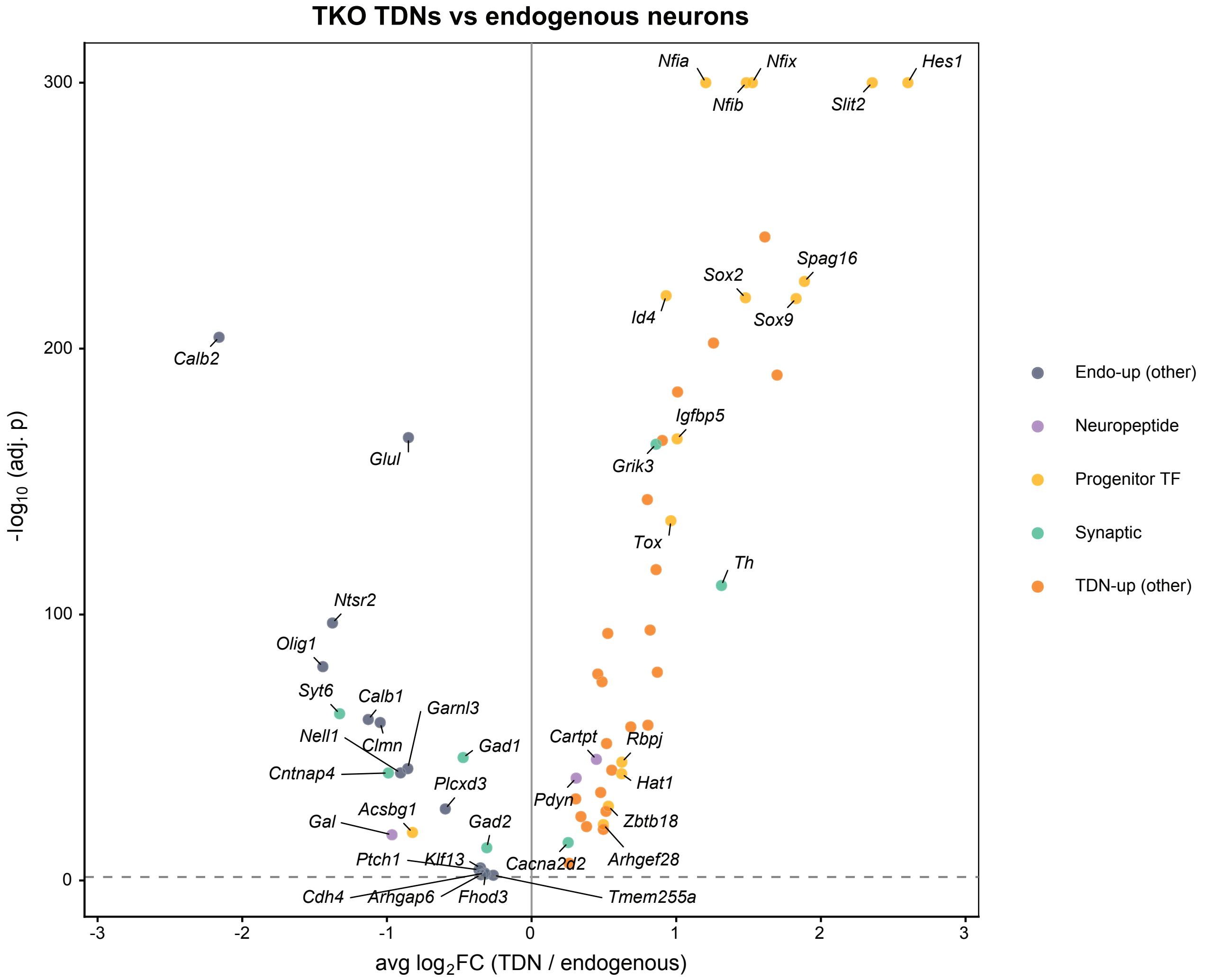


**b**

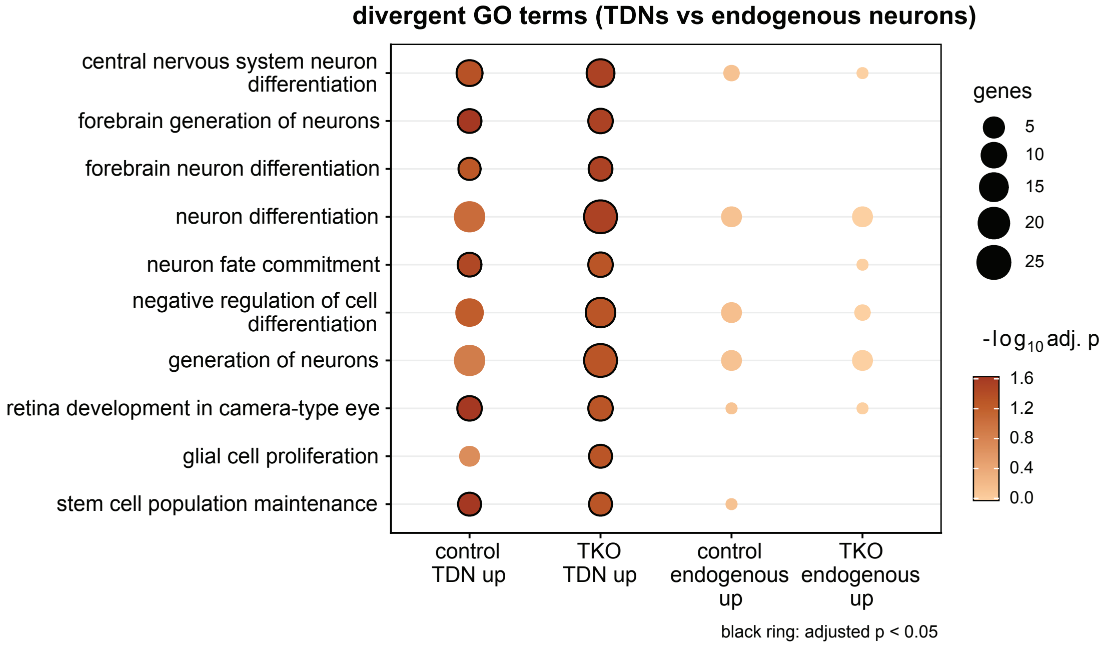


Duncan LH et al., Supplementary Figure 16

### Supplemental Figure 17

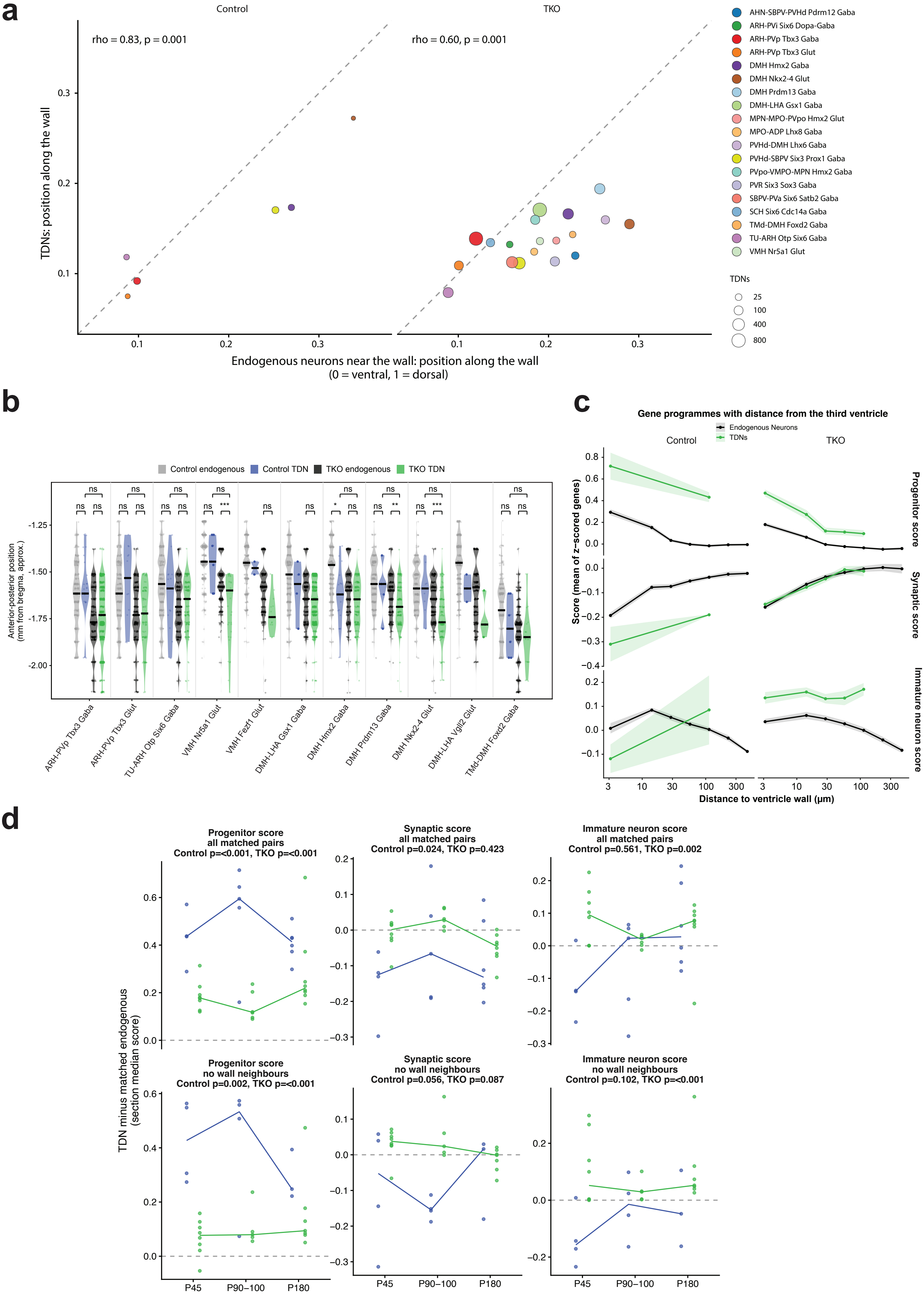


Duncan LH et al., Supplementary Figure 17

### Supplemental Figure 18

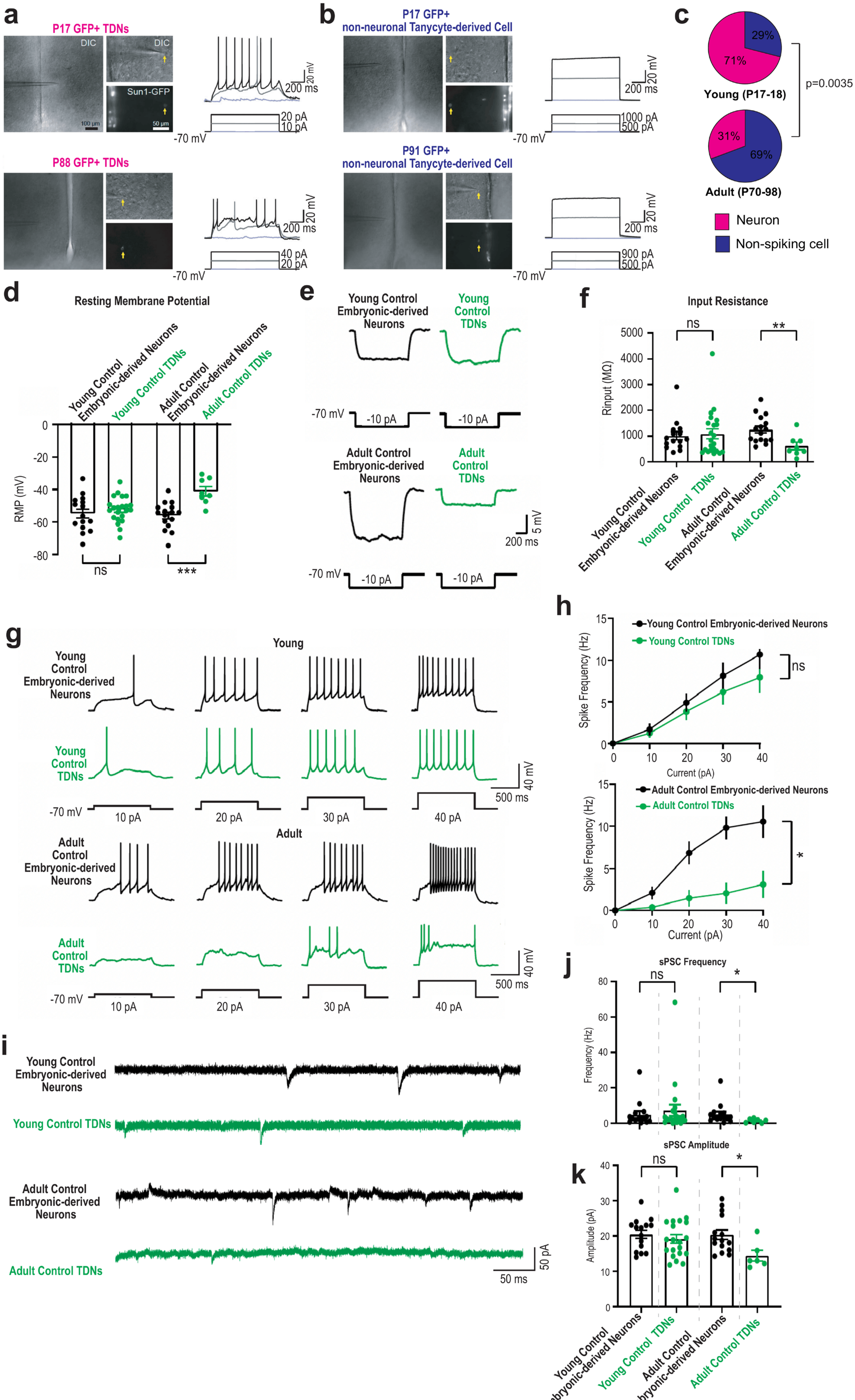


Duncan LH et al., Supplementary Figure 18
