## Supplemental Figure 5 for "Neuronal subtype specification and functional maturation diverge during postnatal hypothalamic neurogenesis"

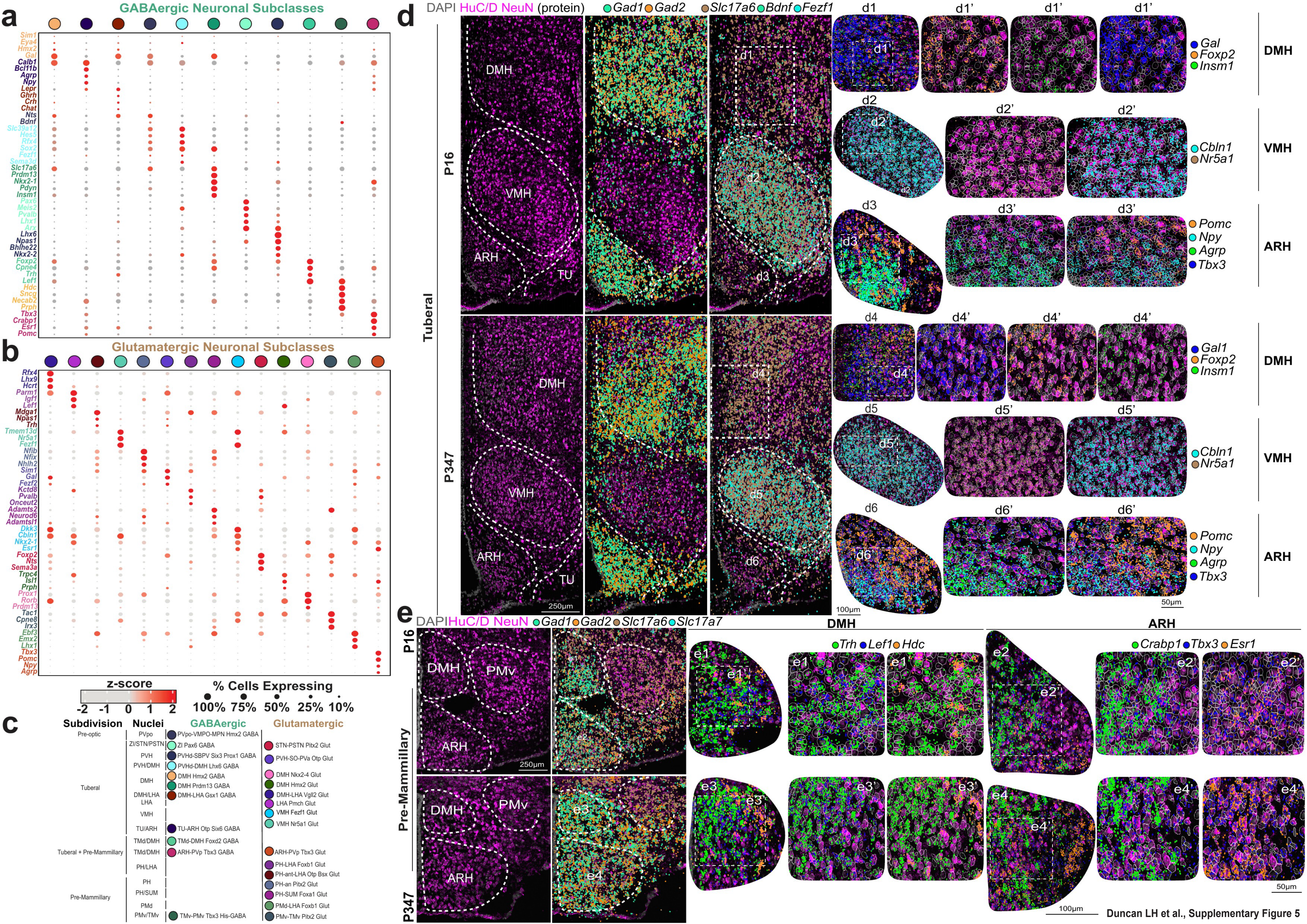



**c**

| Subdivision | Nuclei | GABAergic | Glutamatergic |
| --- | --- | --- | --- |
| Pre-optic | PVpo | PVpo-VMPO-MPN Hmx2 GABA | |
| Tuberal | ZI/STN/PSTN | ZI Pax6 GABA | STN-PSTN Pitx2 Glut |
| | PVH | PVHd-SBPV Six3 Prox1 GABA | PVH-SO-PVa Otp Glut |
| | PVH/DMH | PVHd-DMH Lhx6 GABA | |
| | DMH | DMH Hmx2 GABA | DMH Nkx2-4 Glut |
| | | DMH Prdm13 GABA | DMH Hmx2 Glut |
| | DMH/LHA | DMH-LHA Gsx1 GABA | DMH-LHA Vgll2 Glut |
| | LHA | | LHA Pmch Glut |
| | VMH | | VMH Fezf1 Glut |
| | | | VMH Nr5a1 Glut |
| | TU/ARH | TU-ARH Otp Six6 GABA | |
| Tuberal + Pre-Mammillary | TMd/DMH | TMd-DMH Foxd2 GABA | |
| | TMd/DMH | ARH-PVp Tbx3 GABA | ARH-PVp Tbx3 Glut |
| | PH/LHA | | PH-LHA Foxb1 Glut |
| | | | PH-ant-LHA Otp Bsx Glut |
| Pre-Mammillary | PH | | PH-an Pitx2 Glut |
| | PH/SUM | | PH-SUM Foxa1 Glut |
| | PMd | | PMd-LHA Foxb1 Glut |
| | PMv/TMv | TMv-PMv Tbx3 His-GABA | PMv-TMv Pitx2 Glut |



Duncan LH et al., Supplementary Figure 5
